# An individualized digital zebrafish brain linking sensory input, neural dynamics, and behavior

**DOI:** 10.64898/2026.12.20.775679

**Authors:** Yunhao Zhao, Yu Qian, Guanting Liu, Yuxi Li, Xufei Du, Chaoming Wang, Jiulin Du

## Abstract

Building digital brains that connect sensory input, neural dynamics, and behavior is a long-standing goal in systems neuroscience^1,2^ and brain-inspired artificial intelligence^3^. Synapse-resolution microscopic whole-brain connectomes have recently enabled the construction of invertebrate brain models^4–6^. However, vertebrate counterparts remain unavailable, owing largely to the absence of reconstructed whole-brain connectomes. Here, we report z-dBrain, an individualized digital brain of the vertebrate zebrafish that combines a common structural backbone with individual-specific functional fitting. A whole-brain probabilistic connectome, inferred from mesoscopic single-cell projectomes annotated with excitatory and inhibitory identity^7^, constrains signed connections among neuronal populations. Gradient-based fitting to the whole-brain neuronal activity and fictive behavior recorded from an individual zebrafish larva^8^ then resolves these population-level structural constraints into a single-neuron-level individualized connectome. At long horizons, z-dBrain predicts whole-brain neuronal activity with lower error than state-of-the-art baselines while using fewer parameters. The model recapitulates visuomotor adaptation to gain modulation^9^ and evidence accumulation of random-dot motion^10,11^, the two tasks used for fitting. Furthermore, it generalizes to phototaxis^12^ that was withheld from fitting. Leveraging *in silico* perturbations, z-dBrain reveals testable whole-brain mechanisms of these behaviors: visuomotor adaptation via a sparse relay hub, evidence accumulation through a distributed retina-to-hindbrain pathway, and phototaxis driven by an endogenous hindbrain oscillator. As a biologically grounded digital brain, z-dBrain provides a perturbable platform for generating and testing whole-brain mechanistic hypotheses, and paves the way for constructing digital brains of larger vertebrates even without microscopic connectomes.

---

The brain transforms what an animal senses into how it acts through its intrinsic neural connections. Rebuilding the brain in a computer, neuron by neuron, has long been a goal of systems neuroscience^1,2^ and brain-inspired artificial intelligence^3^. Such a digital model allows perturbations at will to test hypotheses that wet-lab experiments cannot address. In particular, because even simple animal behaviors usually engage neurons distributed across the brain, whole-brain-scale studies are required. Such brain-wide investigations, though challenging *in vivo*, can be readily performed *in silico*.

Recent years have witnessed remarkable progress in modeling invertebrate brains. Synapse-resolution connectomes of *Caenorhabditis elegans*^13,14^ and of larval and adult *Drosophila melanogaster*^15,16^ delineate the identity of every neuron and connection, and models built upon these datasets can infer the role of individual neurons^4^, simulate sensorimotor transformations from stimuli to actions^5,6^, and predict neural activity^17^. Whether such whole-brain mechanistic understanding can be extended to vertebrates, however, remains an open question. In vertebrates, reconstruction efforts have so far been confined to limited volumes of the mouse visual cortex^18^ and human cortex^19^; and while whole-brain microscopic datasets of zebrafish larvae have been acquired^20,21^, their complete reconstructions are still pending. Consequently, a whole-brain synaptic wiring diagram for vertebrates is not yet available.

A microscopic connectome, however, is not the only route. For the larval zebrafish, a brain-wide mesoscopic atlas of single-neuron morphology, annotated with excitatory and inhibitory identity and dendrite–axon polarity, yields an inferred connectome across brain-wide individual neurons and subclasses^7^. In parallel, light-sheet microscopy can record most neurons’ activity across the brain of a head-fixed larva while it fictively swims^22,23^, and the ZAPBench dataset pairs such a recording with the visual stimuli the larva experienced and its bilateral fictive motor-nerve signals^8^. We thus combined these ingredients into z-dBrain, a digital zebrafish brain built from a single animal’s data. The mesoscopic atlas bounds which connections may exist and whether each is excitatory or inhibitory, while the larva’s own brain-wide neuronal activity and motor output determine which connections matter and how strongly. Its 70,515 recurrent units stand in one-to-one correspondence with the recorded neurons, 2,000 input units model the retinal ganglion cells (RGCs), and a spinal projection population^24^ is read out into two channels modeling the left and right motor nerves. Gradient-descent fitting within the BrainX ecosystem^25–28^ yields roughly 10^7^ effective connections, forming a closed loop from image to neurons to fictive swim in which every cell and connection can be addressed.

The further ahead z-dBrain predicts, the further it pulls ahead of the ZAPBench baselines^8^, achieving the lowest per-neuron error at horizons of 16 and 32 steps with roughly half the learnable parameters. Predicting activity, however, is not the same as computing the way the brain does, so we looked inside. As illustrative cases, the model recapitulates two computations it was fitted on—closed-loop adjustment of swimming to visuomotor gain^9^ and evidence accumulation of random-dot motion into turns^10,11,29^—and generalizes to phototaxis, withheld from fitting, through an endogenous sensory-entrainable hindbrain oscillator^12^. Because any unit or connection can be lesioned or driven, experiments impossible *in vivo* become routine *in silico*. We then resolved each computation into the circuit it depends on: sparse relay neurons for gain adaptation, a distributed retina-to-hindbrain pathway for evidence accumulation, and the oscillator population itself for phototactic steering. Together, these results show that a precise, cellular-resolution digital brain of a vertebrate can be built without a whole-brain microscopic connectome, and that such a digital brain can serve as a perturbable platform for dissecting whole-brain-scale mechanisms of behavior.

## An individualized digital brain of the larval zebrafish

z-dBrain has to do two things at once for one larva: reproduce the activity of its neurons and reproduce its fictive behavior. To keep it interpretable as well as predictive, every stage has a biological counterpart (Fig. 1a; Methods). Vision enters through 2,000 units standing for retinal ganglion cells (RGCs), 1,000 per retina, driven by a convolutional encoding of the visual stimulus^30,31^. Of these, 1,206 are the RGCs annotated in the recording and 794 were added to equalize the two eyes (Whole-brain calcium-imaging dataset). That drive spreads through a recurrent core of 70,515 units, each matched one-to-one with a neuron in the ZAPBench whole-brain calcium-imaging recording^8^, and through roughly 10^7^ connections between them. At the motor end, a population of spinal projection neurons (SPNs)^24^ is read out into two channels that model the recorded fictive motor-nerve signals, from which four behaviors follow: left, right, up (forward swimming), and stop.

**Fig. 1.**
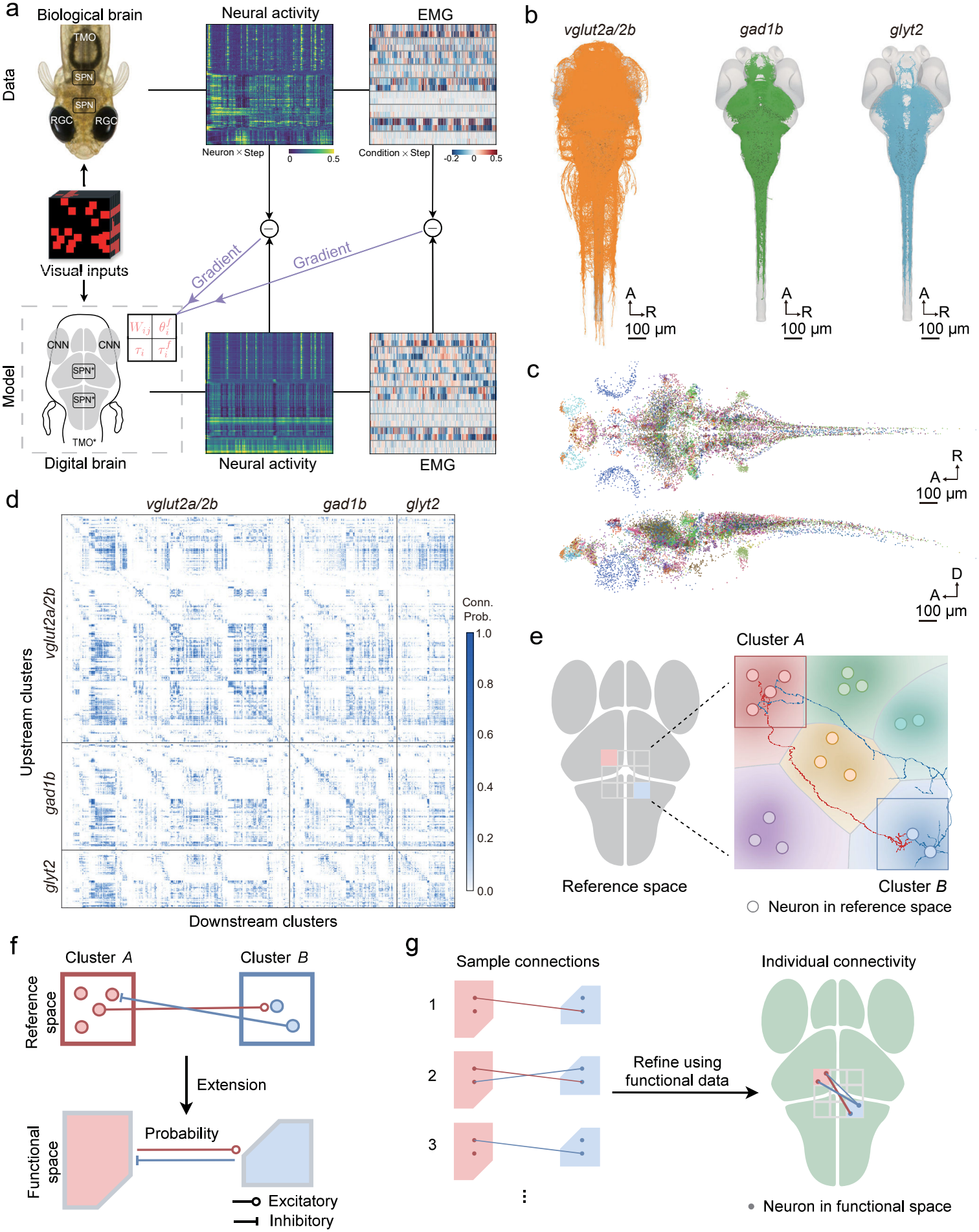
Constructing a structure-constrained whole-brain model of the larval zebrafish. **a**, Model architecture. A CNN front-end encodes the visual stimulus and drives RGC input units feeding a recurrent excitatory–inhibitory network, whose non-RGC units correspond to recorded neurons; a readout of spinal projection neuron (SPN) output units gives the motor output. Fit by gradient descent to the whole-brain activity and bilateral fictive motor-nerve signals (labeled EMG in the panel) of a fish viewing the same stimuli (⊖, prediction error). Learnable: CNN, readout, single-neuron dynamics, connection weights. **b**, Reference mesoscopic connectome. Its reconstructed neurons fall into three neurotransmitter classes, shown by morphology, count, and dorsal-view soma position: glutamatergic *vglut2a/2b*, GABAergic *gad1b*, and glycinergic *glyt2*. A, anterior; L, lateral; scale bars, 100 *μ*m. **c**, Somata of the 600 subclasses, one dot per soma colored by subclass. Top, dorsal; bottom, lateral view. **d**, Subclass-to-subclass connection-probability matrix (Eq. 1); rows (upstream) and columns (downstream) ordered by class then subclass. **e**, Partition of a standard brain by the 600 subclasses. Each location is assigned to the subclass it most resembles; color, subclass; shade, similarity. Inset, six subclasses partitioning a 3 × 3 grid; gray dots, structural neurons; red and blue morphologies, subclass-A and -B neurons that connect to the other subclass. **f**, From neurons to regions. The subclass-A-to-subclass-B connection probability *P*_*AB*_ attaches to the corresponding pair of regions (red, blue), where it sets how many candidate connections that pair may keep during refinement; the candidates themselves follow cell-level connections between matched reference neurons. Open circles, excitatory; bars, inhibitory. **g**, Individualization. Anatomical priors derived from the reference connectome define a distribution of candidate wirings; these candidate wirings (left) are refined by fitting one fish’s functional data, yielding its individualized effective connectivity (right).

Which of the 70,515^2^ possible recurrent connections should exist? Anatomy narrows them first. A single-cell morphological atlas of the larval zebrafish nervous system and its cell-type-level inferred connectome^7^ sorts reconstructed neurons into 600 subclasses by soma position, dendritic morphology, axonal projection, and neurotransmitter identity (Fig. 1b,c), and their connections compress into a directed 600×600 matrix *P* of subclass-to-subclass connection probabilities (Eq. 1; Fig. 1d). *P* is not the synaptic adjacency of any single fish. It is a cell-type-scale structural prior with two jobs: each entry *P*_*AB*_ caps how many candidate connections a subclass pair may keep during refinement, and the matrix as a whole is the reference the fitted network is later compared against (Fig. 2a). Carrying the atlas onto this larva took a non-rigid registration of the recorded somata into the atlas coordinate frame (Supplementary Fig. 1a,b; Supplementary Note 1) and a parcellation of brain space by the 600 subclasses (Fig. 1e), then transfer of the atlas’s cell-level connections onto nearby recorded neurons, each candidate connection taking its direction from the reference connection and its sign from the presynaptic transmitter (Fig. 1f,g). Anatomy stops here. It says where a connection may exist and whether it excites or inhibits, but not how strong it is in this particular fish.

**Fig. 2.**
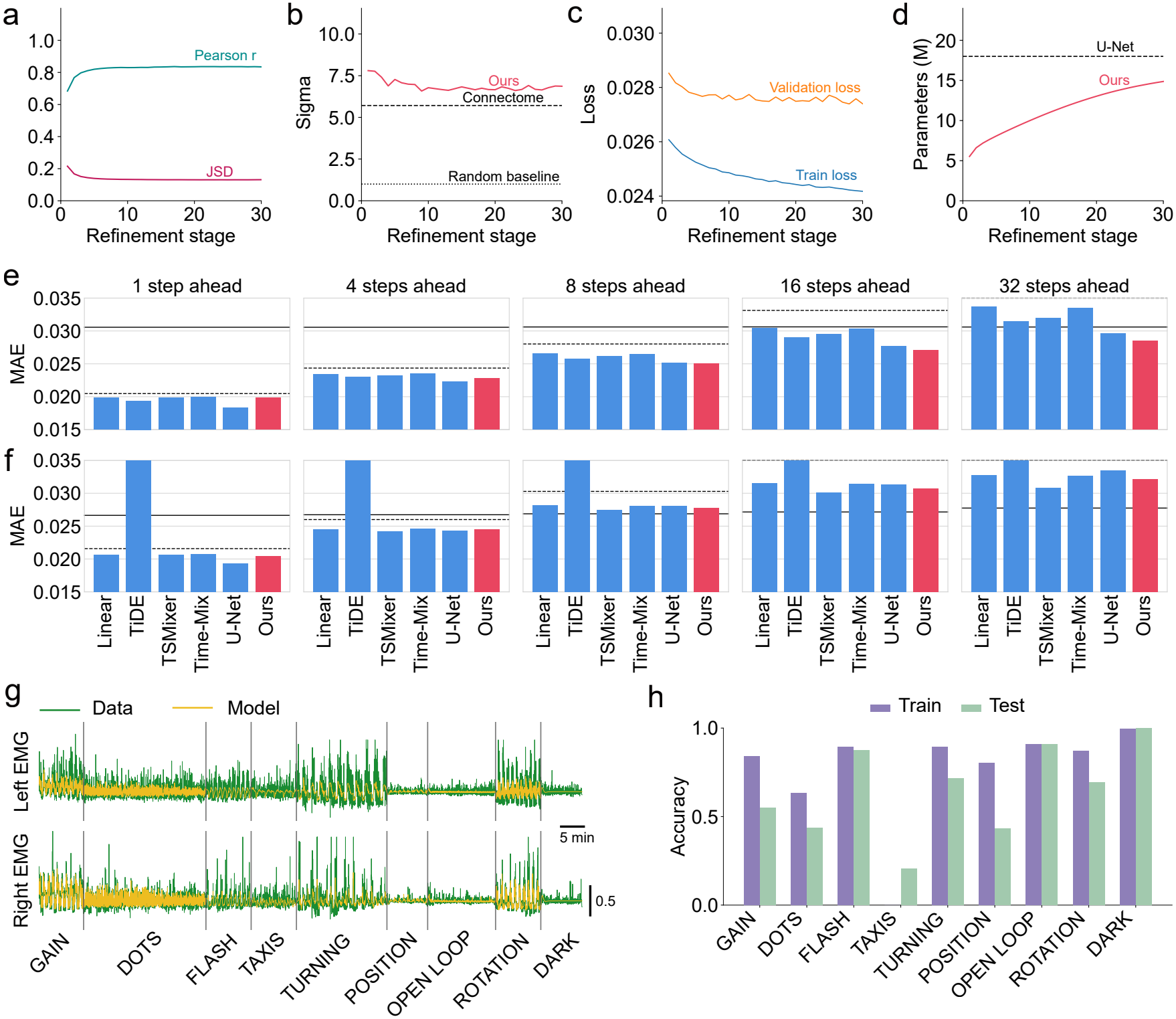
Accurate whole-brain prediction across visual conditions, closing the loop to behavior. **a**, Agreement between model connectivity and the reference connectome across the 30 refinement stages (Fig. 1e–g), both summarized as subclass-to-subclass connection-probability matrices. Pearson *r*, correlation between corresponding entries of the two matrices (Fig. 1d); Jensen–Shannon divergence (JSD), divergence between their off-diagonal connection-probability distributions. Higher *r* and lower JSD mean closer agreement. **b**, Small-world index *σ* = (*C*/*C*_rand_)/(*L*/*L*_rand_) across refinement (blue), with *C, L* the clustering coefficient and mean shortest-path length of the model network and *C*_rand_, *L*_rand_ those of an Erdős–Rényi network matched in size and edge density. Black dashed, reference connectome; red dotted, random baseline (*σ* = 1). **c**, Training and validation loss (grand-average MAE) across refinement; each point averages that stage’s five training epochs. **d**, Learnable-parameter count across refinement (blue), the nonzero parameters of the sparse recurrent matrix plus the fixed non-recurrent trainable parameters; dashed, the U-Net baseline. The topology carried into model training is the one retained at stage 10. **e**, Prediction error on the eight training conditions versus ZAPBench baselines^8^ (linear, TiDE, TSMixer, Time-Mix, U-Net; ours red), at horizons 1, 4, 8, 16, and 32 steps given up to four steps of history. Grand-average MAE over the 70,515 non-RGC neurons (lower is better; values beyond the display range clipped to the axis limits). Solid, stimulus baseline; dotted, mean baseline. **f**, As in **e**, for the phototaxis (TAXIS) condition withheld from training. **g**, Two-channel fictive motor-nerve signal from full within-condition rollout (yellow) versus recording (green); the two channels are time-aligned within each condition and then concatenated across all nine conditions. **h**, Train and test accuracy of the four discrete behaviors (left, right, up, stop) per condition; values above.

The larva’s own data set the strengths, in two phases (Connectivity individualization and model training). Thirty rounds of individualization each drew a fresh candidate graph, trained it briefly by gradient descent^25–28^, and pruned the candidates the recorded activity did not support. The topology retained at round ten then stayed fixed while the connection strengths, the visual front-end, the single-neuron time constants, and the motor readout were trained jointly against that larva’s per-neuron activity and fictive motor output under the same visual stimuli (Fig. 1g). Each unit’s excitatory or inhibitory sign was frozen at initialization throughout, so a connection could strengthen or fall away but never switch sign. What comes out is an individualized whole-brain network of roughly 10^7^ effective connections. Anatomy decides what is possible; function decides what matters and how much.

### The digital brain predicts brain-wide neural dynamics and behavior

Refinement improved the fit while holding the network’s population statistics close to the atlas. Stage by stage, the connection-probability matrix between functional subclasses moved toward the atlas matrix, reaching a Pearson correlation of *r* ≈ 0.85 while the Jensen–Shannon divergence between the two fell in parallel (Fig. 2a), and training and validation loss dropped alongside (Fig. 2c). Pruning draws its per-subclass-pair retention quota from that same atlas matrix (Subclass parcellation and subclass-level connectivity statistics), so this agreement is in part imposed rather than discovered; what refinement adds is that the activity fit improved under the constraint. Biological neural networks are typically small-world^32–34^; so was the refined network (*σ* ≈ 6), near the reference connectome’s value and well above a random-network baseline (*σ* = 1; Fig. 2b). The network carried into training held about 10 million learnable parameters, against the 18 million of the U-Net baseline^8^ (Fig. 2d).

The further ahead the model had to predict, the further it pulled ahead of the ZAPBench baselines^8^. At the shortest horizon the U-Net was marginally more accurate. From there our model’s error rose most slowly of any method across the 32 steps (Supplementary Fig. 2b), and at 16 and 32 steps ahead it gave the lowest per-neuron error of any method tested (Fig. 2e). Averaged over the full horizon, its error was lower than the U-Net’s in five of the eight training conditions and slightly higher in the remaining three, POSITION, OPEN LOOP, and DARK (Supplementary Fig. 2a), at about half the parameter cost. The same held for a stimulus it had never seen: on the phototaxis (TAXIS) condition, withheld from training, it again ranked among the lowest long-horizon errors (Fig. 2f).

The model’s motor output tracked the animal’s. Over the nine conditions taken as one concatenated recording, the two-channel fictive motor signal read out from its SPN units followed the recorded motor-nerve activity (Pearson *r* = 0.523 ± 0.012; Fig. 2g). A four-way classifier read the same discrete behaviors from model and recorded activity, with test accuracy from 44% (DOTS) to 100% (DARK) and above 90% on the FLASH, TAXIS, and OPEN LOOP stimuli (Fig. 2h). The four labels are unevenly distributed within a condition, so the floor these accuracies clear is each condition’s majority-class rate rather than the 25% four-way chance level.

### The digital brain localizes optomotor gain adaptation to a sparse circuit

Put in a closed loop with its own visual world, z-dBrain adjusted its swimming the way the fish does. A larval zebrafish swims forward to hold station against a forward-moving scene, as if drifting backward in a current, and a gain factor scales the visual consequence of each swim bout: fish reduce effort at high gain and increase it at low gain^9^. We placed z-dBrain in the same loop, letting its motor readout set the grating it saw next. Its fictive motor signal tracked the recording through the loop (Pearson *r* = 0.43 ± 0.03; Fig. 3a). The recording contained only gain multipliers of 1.0 and 2.0, yet the model handled the values in between, cutting swim-bout power further as the multiplier rose (Fig. 3b). Its population dynamics switched state at the block transitions as the fish’s did: the whole-brain trajectory in principal-component space accelerated sharply at each block onset, under both low→high and high→low transitions (Fig. 3c). Because we fit the model to activity and motor output rather than to the circuit behind them, we could now ask which parts of that circuit the behavior needs.

**Fig. 3.**
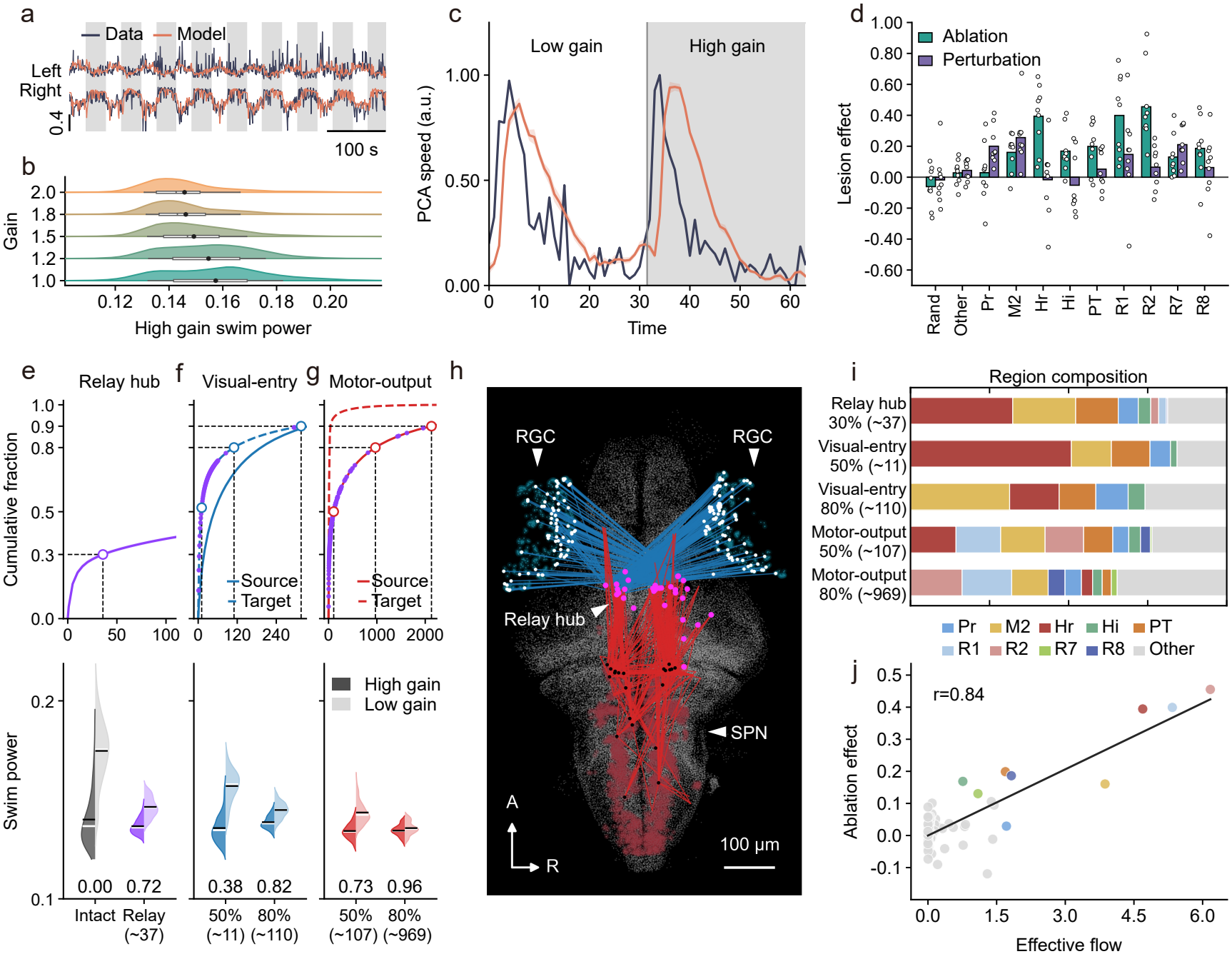
Optomotor gain adaptation is reproduced by a sparse visuomotor circuit. **a**, Closed-loop gain rollout, in which the two-channel fictive motor-signal readout is converted to swim power and then to visual velocity; the resulting grating is returned as the next visual input^9^. Two-channel motor-signal-derived swim power for the left and right channels (Model, red; Data, dark blue) across alternating gain blocks (gray, high gain). Scale bars, 0.4 (vertical) and 100 s. **b**, High-gain swim-power distributions from post-training closed-loop trials at gain multipliers 1.0–2.0. Only the 1.0 and 2.0 multipliers appear in the recorded data; 1.2, 1.4, 1.6, and 1.8 test generalization. **c**, Speed of the whole-brain trajectory in 2D principal-component space (PCA speed), averaged over the nine alternating low-/high-gain blocks of the GAIN condition for both low→high and high→low transitions (Model, red; Data, dark blue). Gray, high-gain epoch; shaded band, s.d. **d**, Lesion effect, the loss of the low- versus high-gain behavioral distinction (0, intact; 1, abolished), after lesioning each optomotor region by ablation (green) or perturbation (purple). Regions: pretectum (Pr), migrated posterior tubercular region (M2), rostral and intermediate hypothalamus (Hr, Hi), posterior tuberculum (PT), and rhombomeres R1, R2, R7, and R8; Rand (random units) and Other (non-optomotor regions), controls. Bars, mean across the nine model fits; points, individual fits. Ablation effects (mean ± s.d.): Pr 0.029 ± 0.189, M2 0.161 ± 0.120, Hr 0.394 ± 0.203, Hi 0.169 ± 0.141, PT 0.199 ± 0.157, R1 0.399 ± 0.259, R2 0.455 ± 0.249, R7 0.130 ± 0.133, R8 0.186 ± 0.184; both controls near zero. **e**, Relay-hub concentration and lesion. Top, cumulative fraction of whole-brain effective flow over units ranked by flow; dashed line, the fraction carried by the relay hubs, the highest-flow units that are neither RGCs nor SPN output units. Bottom, high- (dark) and low-gain (light) swim-power distributions for the intact model and the relay-hub lesion; lesion effect below each pair. **f**, Visual-entry bottleneck and lesion. Top, cumulative fraction of visual-entry (RGC-to-brain) flow over units ranked by flow, source (solid) and target (dashed); open markers, 50% and 80% coverage, reached at ~11 (0.02%) and ~110 (0.16%) target neurons. Bottom, swim-power distributions lesioning the visual-entry targets at those two coverages; lesion effects 0.38 ± 0.06 and 0.82 ± 0.06. **g**, Motor-output bottleneck and lesion. As in **f** for the motor-output (brain-to-SPN) projection, whose 50% and 80% coverage need ~107 (0.15%) and 969 (1.4%) source neurons; lesion effects 0.73 ± 0.10 and 0.96 ± 0.02. **h**, Sparse high-effective-flow edges on the standard brain (dorsal view). Shown are the edges jointly explaining 80% of visual-entry and 80% of motor-output flow. Edge color: blue, from RGCs (visual entry); red, onto SPN output units (motor output); green, neither. Purple dots, relay hubs. Scale bar, 100 *μ*m; A, anterior; R, right. **i**, Regional composition of the key groups: fraction of each lesion group (relay hubs; visual-entry and motor-output cores at 50% and 80% coverage) falling in each optomotor region from **d**, remainder in Other. **j**, Each region’s incident effective flow versus its ablation effect, one point per region. Point color, flow biased toward visual entry (blue) or motor output (red). Labeled: Pr, M2, Hr, Hi, PT, R1, R2, R7, R8.

Which brain regions does this adaptation depend on? We took each candidate region in turn, either ablating it by silencing its units or perturbing it with an unstructured exogenous drive (In silico lesion), and scored the resulting loss of the behavioral difference between low and high gain (Fig. 3d; Supplementary Fig. 3a,e). Candidates were regions implicated in zebrafish optomotor processing^35,36^, together with hypothalamic and posterior-tubercular regions supported by zebrafish anatomy and behavior^37,38^. Ablation cost most in the anterior hindbrain and the rostral hypothalamus: rhombomeres R2 and R1 cost 0.455 ± 0.249 and 0.399 ± 0.259 of the gain distinction and the rostral hypothalamus (Hr) 0.394 ± 0.203 (mean ± s.d. across the nine fits). The spread across fits is wide relative to the gaps between these three, so their order is not resolved. The pretectum (Pr, 0.029 ± 0.189) had little average effect and the adjacent migrated posterior tubercular region (M2, 0.161 ± 0.120) a modest one. Both controls, random units and non-optomotor regions, left the gain difference nearly intact.

To resolve how the network implements this at single-unit resolution, we scored every connection by *effective flow*, which combines how much a perturbation changes the presynaptic unit, how strongly the trained connection transmits that change, and how much leverage the postsynaptic unit has on behavior (Methods; Supplementary Note 3). Flow proved sharply concentrated. Roughly 37 neurons, 0.05% of the whole brain, carried 30% of the total, most in the forebrain and a smaller group in the anterior hindbrain (Fig. 3e; Supplementary Fig. 3c). We call these highest-flow units, neither RGCs nor SPN output units, the relay hubs. Ablating them during closed-loop trials cut the low- versus high-gain swim-power difference by 0.72 ± 0.10: within the fitted model, this sparse population is required for gain-dependent adaptation.

The optomotor response runs from vision to movement, so we resolved flow at its two ends, from RGCs into the brain and from the brain onto the SPN units. The highest-flow edges lie predominantly along these two pathways, so the analysis selects them rather than assuming them (Supplementary Fig. 3d). Visual entry was the tighter bottleneck: about 11 neurons, 0.02% of all units, carried half the RGC-to-brain flow (Fig. 3f). Motor output was broader but still sparse, needing about 107 neurons (0.15%) for half the brain-to-SPN flow (Fig. 3g). Ablating either set degraded gain adaptation, the more so as coverage widened (Fig. 3f,g). The relay hubs, selected by whole-brain inflow alone, turned out to sit in both: at 80% coverage, 91 ± 7% of the top 20 relay hubs were simultaneously visual-entry targets and motor-output sources (Supplementary Fig. 3b). Flow also explained why lesioning flagged the regions it did. Relay hubs and visual-entry cores sat in pretectal areas and hypothalamus, motor-output cores more widely across R1 and R2 (Fig. 3i), and a region’s total effective inflow tracked how much ablating it cost (Pearson *r* = 0.84 across regions), with Hr, R1, and R2 at the high-flow, high-effect extreme (Fig. 3j). z-dBrain therefore reproduces optomotor gain adaptation and implements it through a sparse circuit in which relay hubs carry most of the flow from visual input to motor output (Fig. 3h).

### The digital brain accumulates and thresholds motion evidence

In the zebrafish random-dot task, dots move coherently to the left or right with graded coherence, and the fish commits to a turn after accumulating motion evidence^10^. We presented z-dBrain with the same stimuli and decoded leftward and rightward turns from its fictive motor output with a sparse linear readout, fit on the other real conditions together with synthetic motion samples built from the ROTATION condition, then frozen (Motor readout and behavioral decoding). Choice accuracy rose throughout the stimulus period and scaled with motion coherence, from chance at 0% coherence to a peak of 89.7 ± 5.4% at 100% coherence (mean ± s.d. over the nine models; Fig. 4a).

**Fig. 4.**
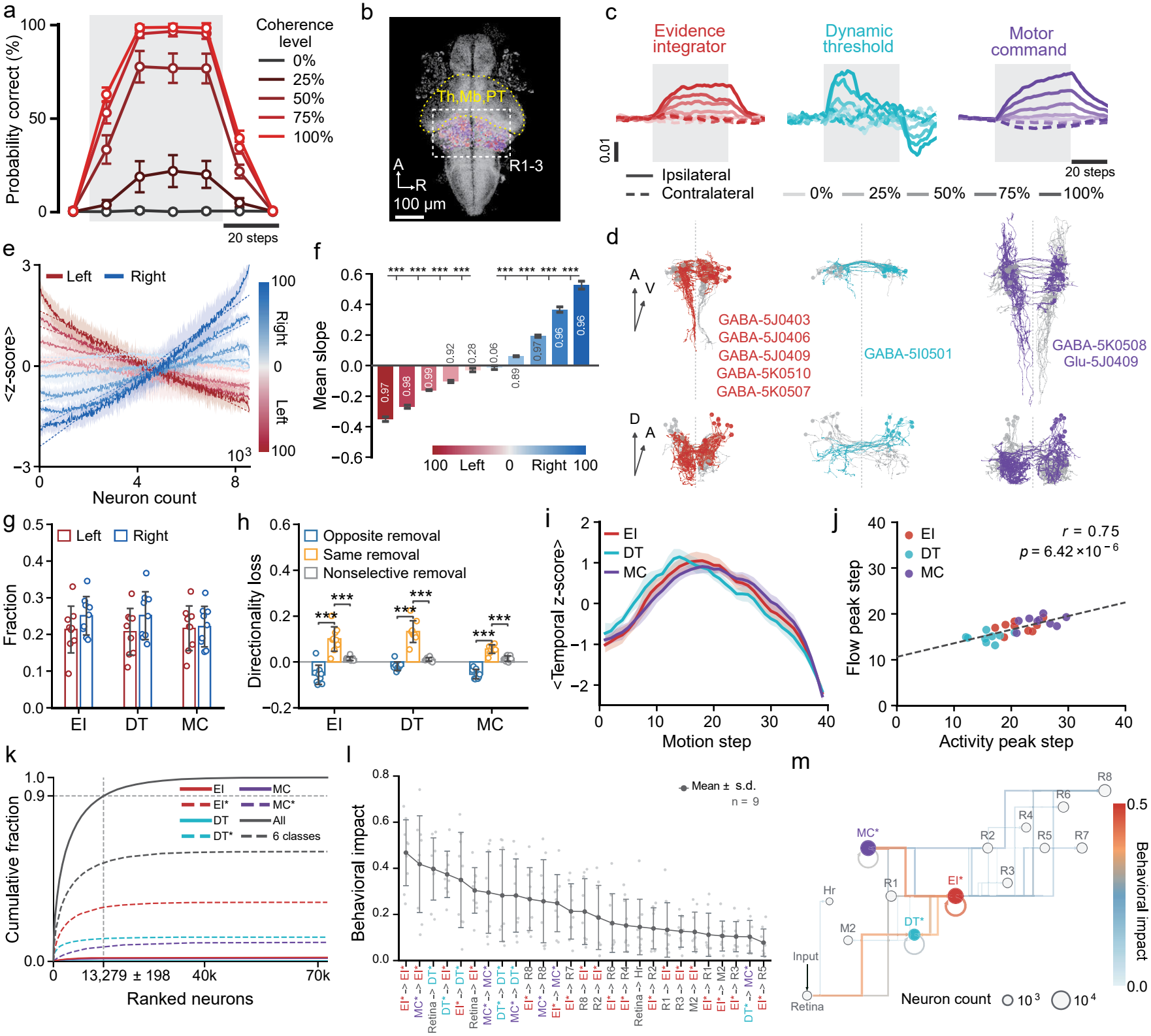
Whole-brain representation of DOTS visual evidence, hindbrain functional-group dynamics, and the effective flow that carries the direction readout. Random-dot stimulus^10^: dots move coherently left or right at one of five coherence levels during steps 21–60 of each 80-step cycle. Evidence integrator (EI), red; dynamic threshold (DT), cyan; motor command (MC), purple. Unless stated otherwise, curves, bars, and error bars give the mean ± s.d. across nine models. **a**, Accuracy of the direction read from the frozen SPN decoder, balanced across leftward and rightward stimuli within consecutive 10-step windows. Shade, coherence; gray, the motion window. **b**, Somata of the rhombomere 1–3 (Rh1–3) units whose preferred direction agrees with their hemisphere, in one model. Colored, EI, DT, and MC units; gray, other units; dashed line, the hemisphere boundary. Across the nine models these criteria give 833 ± 356 EI, 114 ± 32 DT, and 1,084 ± 332 MC units. **c**, Direction-specific reference traces of the three classes (columns), each referenced to its condition mean over cycle steps 1–20. Solid and dashed, preferred and nonpreferred stimulus; shade, coherence. Matching a unit’s activity to these six traces sets its class and preferred direction. **d**, Mesoscopic-connectome morphologies of EI, DT, and MC units, up to 10 per side per class. Dashed line, midline; colored, one-side exemplars; gray, contralateral. **e**, Continuous direction code of the non-retinal units of the midbrain, posterior tuberculum, and thalamus (midbrain/PT/Th) that receive direct RGC input, 8,577 ± 280 units per model. Units are ranked within each model by their left-minus-right motion response at 100% coherence and pooled into 500 rank bins, so the abscissa runs from left to right preference. Abscissa, mean unit count at each bin center (10^3^ neurons); ordinate, motion-window mean *z*-score. Red and blue, leftward and rightward stimulus; shade, coherence; dashed, the linear trend. **f**, Slopes of the ten mean curves of **e**, ordered L100, L75, L50, L25, L0, R0, R25, R50, R75, R100; bar color continues the direction and coherence code of **e**. Bar height, *z*-score per 10^3^ neurons; number, *R*^2^ of the fit; error bars, 95% CI from 2,000 moving-block residual bootstraps. Brackets, one-sided slope comparisons between adjacent coherences within each direction series; all eight *P*_bootstrap_ < 0.001. **g**, Fraction of left-selective and right-selective sources among the midbrain/PT/Th inputs to the Rh1–3 EI, DT, and MC units. Red and blue, left- and right-selective; open circles, individual models. **h**, Loss of directionality per removed edge after masking the opposite-selective, same-selective, or nonselective upstream connections of those units. Directionality is the preferred-minus-nonpreferred activity over steps 21–60; the ordinate is the intact-minus-masked difference per 10^4^ masked edges. Open circles, individual models; error bars, s.d. across the nine fits; gray line, zero loss. Same-selective removal cost 0.100 ± 0.053 (*z*-score per 10^4^ masked edges) for EI, 0.132 ± 0.047 for DT, and 0.056 ± 0.019 for MC. It was tested against opposite-selective and nonselective removal by one-sided paired *t*-tests over the nine model fits, Holm-corrected across the six tests: EI *P* = 1.17 × 10^−5^ and 9.44 × 10^−4^, DT 5.91 × 10^−6^ and 1.17 × 10^−4^, MC 6.88 × 10^−6^ and 2.67 × 10^−4^. **i**, Instantaneous absolute incident effective flow of the Rh1–3 EI, DT, and MC units, *z*-scored per unit and averaged within class; source steps 21–59 are shown as motion steps 1–39. **j**, Timing of the stimulus-activity peak against the absolute-incident-flow peak, one point per functional class and model (*n* = 27; EI red, DT cyan, MC purple). Dashed line, ordinary least-squares fit; two-sided Pearson *r* = 0.751, *P* = 6.42 × 10^−6^, slope 0.298, *R*^2^ = 0.564. The 27 points are three classes within each of nine fits and are not independent, so this *P* value is anticonservative (Statistics and reproducibility). **k**, Cumulative absolute effective flow across whole-brain units, ranked by incident flow within each model and pooled on a common rank axis. Black solid, all units; solid red, cyan, and purple, EI, DT, and MC, with EI^*^, DT^*^, and MC^*^ dashed in the same colors; black dashed, the six functional groups combined. Horizontal dashed line, cumulative fraction 0.9; vertical dashed line, the unit count at which it is first reached. **l**, Lesion effect of the 27 directed population projections shared by every model’s 50 highest-flow projections, one projection lesioned at a time. Each model yielded 3,264 ± 317 nonzero directed projections in total. Light gray, individual models; dark gray points and line, model mean; projections ordered by decreasing mean impact. The five heaviest are EI^*^-to-EI^*^ (0.47), MC^*^-to-EI^*^ (0.42), retina-to-DT^*^ (0.40), DT^*^-to-EI^*^ (0.37), and EI^*^-to-DT^*^ (0.35); impact then falls smoothly to 0.08 for the weakest, EI^*^-to-R5. Abscissa labels carry the EI, DT, and MC colors for functional groups and black for arrows and anatomical regions. **m**, Population-level network of the 27 shared projections of **l**. Nodes, functional or anatomical populations sized by neuron count; EI^*^, DT^*^, and MC^*^ carry their class color, other nodes are white. Arrows run from source to target, with self-connections drawn as loops; edge color runs cool to warm with the mean behavioral impact of **l**. Symbols in **f** refer to the bootstrap tests and those in **h** to the Holm-corrected *t*-tests.

Matching each unit’s coherence-resolved activity against six direction-specific reference traces recovered all three functional populations that real larvae use for this task^10^: evidence-integrator (EI) units whose activity ramped with accumulated evidence, dynamic-threshold (DT) units whose activity rose and then declined, and motor-command (MC) units whose activity built toward the ensuing turn (Fig. 4b,c). Their anatomy matched too. Mapping representative units of each population into the reference atlas^7^ placed their somata and morphologies where the GABAergic and glycinergic EI, DT, and MC cell types sit in the larva, cell types identified by functional imaging during this same task and then reconstructed by correlative light and electron microscopy^29^ (Fig. 4d). The model’s populations therefore match the recorded ones in both response profile and anatomy.

Where does that direction preference come from? Every unit and connection in z-dBrain is accessible, so we traced the selectivity back toward the retina. Among the non-retinal units receiving direct RGC input in the midbrain, posterior tuberculum, and thalamus, the first processing layer downstream of the retina, direction-selective signals were already present, grading systematically from fully leftward through zero to fully rightward coherence (Fig. 4e; Supplementary Fig. 4a). The gradient steepened with every step up in coherence (Fig. 4f), so the early signal grew with the evidence. Each EI, DT, and MC unit nevertheless received substantial input from both left- and right-selective units of this layer (Fig. 4g; Supplementary Note 4). What made a unit directional was which of those inputs it used: removing the inputs matched to a target’s own preference cost more directionality per removed edge than removing opposite-selective or nonselective inputs (Fig. 4h; Supplementary Fig. 4b). Each population’s selectivity therefore came from its matched visual channel, not from direction-selective input indiscriminately.

Applied to this task, effective flow traced the recurrent circuitry carrying motion evidence from visual input to motor output, and each population contributed at its own moment in the trial: incident flow through the EI, DT, and MC units rose and fell within the motion window, peaking at motion step 18, 14, and 18 respectively (Fig. 4i). When a class’s flow peaked tracked when its stimulus-evoked activity peaked (Fig. 4j), so recruitment and contribution were locked to the same phase of the trial. Flow was spread unevenly across units as well as in time, 13,279 ± 198 of the 70,515 units carrying 90% of the whole-brain total (Fig. 4k). These spanned all six functional populations, the EI, DT, and MC neurons of the anterior hindbrain and their counterparts elsewhere (EI^*^, DT^*^, and MC^*^), which together carried 0.724 ± 0.088 of that total (Supplementary Fig. 4c).

Which of these projections does the decision run on? In each model we lesioned the 50 highest-flow population-to-population projections one at a time and scored the fraction of action labels that changed. Twenty-seven projections entered every model’s top 50, and their lesion effects ranked consistently across the nine (Fig. 4l). The five heaviest all terminated on EI^*^ or DT^*^, led by EI^*^-to-EI^*^ (mean impact 0.47) and MC^*^-to-EI^*^ (0.42). Assembled into a directed network, the 27 formed a recurrent core with a single hub (Fig. 4m): retinal input entered at DT^*^ and EI^*^, the three functional groups were reciprocally connected and each carried a self-projection, and EI^*^ took part in 20 of the 27 projections while distributing to nine anatomical populations spanning R1–R8 and M2. Impact followed the same layout, the nine heaviest projections lying within the retina–EI^*^–DT^*^–MC^*^ core and every projection touching a rhombomere or M2 ranking tenth or below. Motion decisions therefore ran through a compact set of population-level projections, whose ranked lesion effects are specific causal predictions to test *in vivo*.

### The digital brain generalizes to phototaxis via an endogenous oscillator

So far, every test used a condition whose neural data z-dBrain was trained on. A stricter test is one the model never trained on. We held phototaxis, the fish’s tendency to steer toward light, out of training entirely, then asked whether the digital brain still reproduces what a real larva uses to perform it: the same neurons, the same population dynamics, and the same steering.

In the larva, the turn toward light is set by a small, self-oscillating group of hindbrain neurons, the anterior rhombencephalic turning region. Its left and right halves take turns firing, one active while the other is quiet, and each swing biases the next swim bout toward one side^12^. To look for a counterpart in z-dBrain without assuming the answer, we identified hindbrain oscillator-like units (HBOs) under dots-dark, a uniform zero-coherence dot field carrying no left–right preference and no phototactic cue, keeping the hindbrain units that split most cleanly into two antiphase halves (Supplementary Fig. 5a; Phototaxis generalization and oscillator analysis). Dots-dark is also the background of the withheld phototaxis stimulus, so the two share a baseline but not the unilateral light that drives the turn. Labels were fixed once per model and reused unchanged in every later analysis. The labeled units formed two bilateral clusters, one on each side of the hindbrain (Fig. 5a), where the oscillator sits in the fish. The population was therefore recovered from the model’s own dynamics, without reference to phototaxis.

**Fig. 5.**
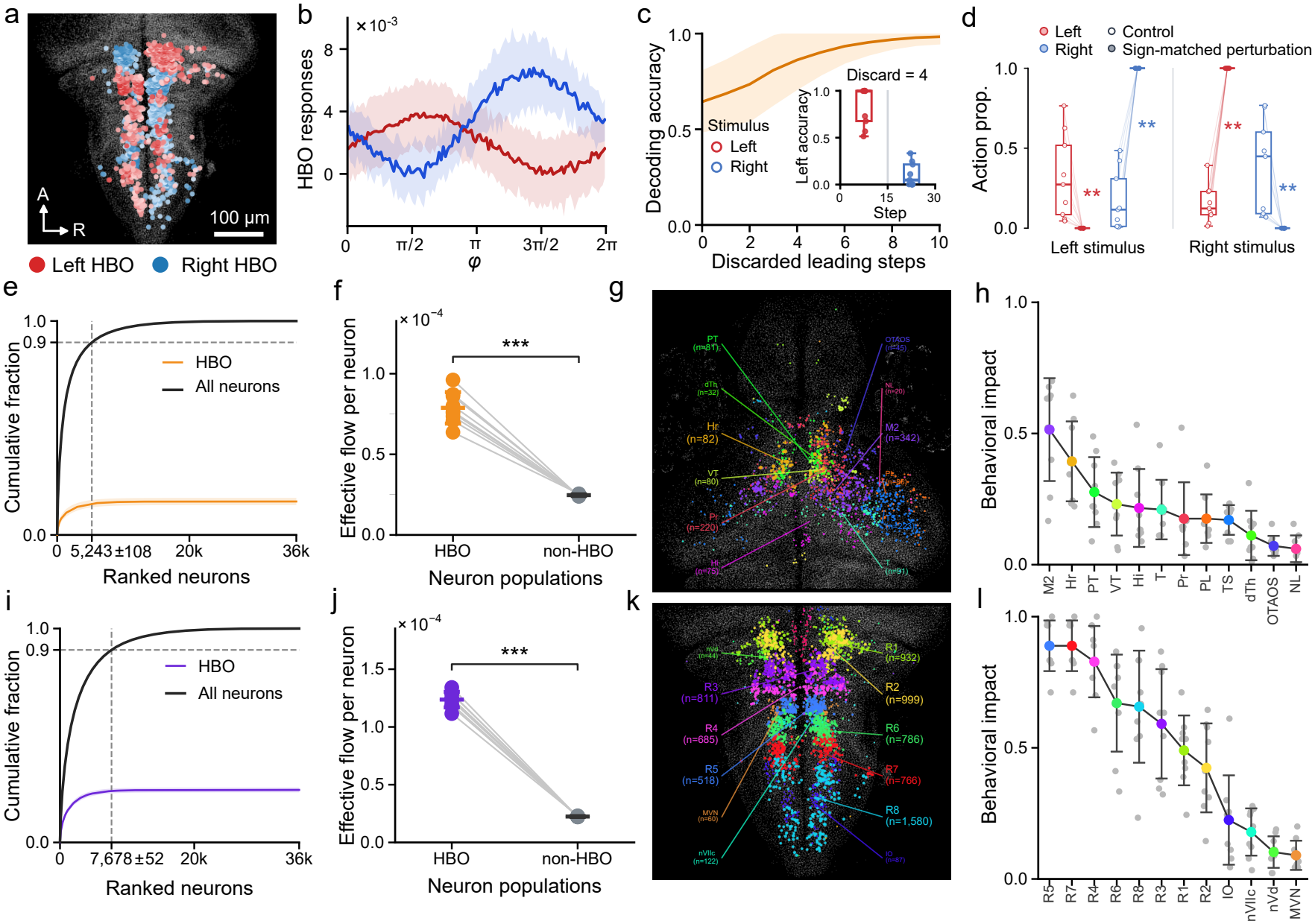
Hindbrain oscillator-like (HBO) units, defined under dots-dark, organize the effective flow that carries the phototaxis direction readout and causally bias turning direction. Left- and right-HBO units are defined once under a bias-free dots-dark condition and reused throughout; left HBO, red; right HBO, blue. Curves and error bars give the mean ± s.d. across nine models. **a**, Anatomy of the left- and right-HBO units in one model, at most 1,000 per side; color intensity, the correlation of a unit’s activity with the same-side reference; gray, all other neurons. Dorsal view; A, anterior; R, right; scale bar, 100 *μ*m. **b**, Dependence of the HBO visual response on oscillator phase during a TAXIS rollout. Phase is the Hilbert phase of the left-minus-right HBO population mean in 120 bins; the response is the population rate of change during stimulation minus the free-running rate at the same phase. **c**, SPN direction decoding under periodic asymmetric phototaxis (taxis-asym), whose 30-step cycle runs 15 steps of left-red/right-dark then 15 of left-dark/right-red. A direction decoder trained on the real turning and rotation conditions and then frozen is applied to the held-out cycles 101–200. Abscissa, steps discarded at the start of each half-cycle; orange line and shading, balanced decoding accuracy. Inset, the proportion decoded as left under left and right stimulus with the first 4 steps discarded (box, nine models). **d**, Left and right action proportion in the five steps after a sign-matched HBO perturbation. Each model drives the HBO units carrying 60% of the cumulative positive output flow toward the stimulated direction, giving each a ±1 input matched to the sign of its own response to that stimulus, over steps 1–5 of a 15-step trial; action is scored over the undriven steps 6–10. Left stimulus perturbs the right-flow HBO and right stimulus the left-flow HBO. Each box holds nine models, each averaged over 200 matched dark initializations; thin lines join control and perturbation within a model. Red and blue, left and right action. All four one-sided paired signed-rank tests reach the floor that *n* = 9 imposes, *P* = 0.00195 raw and *P* = 0.0078 after Holm correction across the four (Supplementary Note 6). Because that floor is set by the sample size rather than by the effect, we also give the count of fits with a consistent sign. **e**, Cumulative non-hindbrain-to-hindbrain (NH2H) absolute effective flow across hindbrain target units, ranked by received flow within each model. NH2H edges have a source outside and a target inside the anatomical prefix set {H, C, S}, and each assigns its full flow to its target. Black, all targets; orange, the HBO under the same ranking; both share the total NH2H flow as denominator. Horizontal dashed line, cumulative fraction 0.9, reached at 5,243 ± 108 units. **f**, Normalized effective flow per neuron for the HBO against the non-HBO units of **e**, the group’s share of total NH2H flow divided by its neuron count. Gray lines join the two values within a model; points, individual models. The within-model ratio is 3.20 ± 0.46-fold (range 2.49–4.02; 9 of 9 fits). One-sided paired *t*-test, HBO > non-HBO; ^***^*P* = 1.26 × 10^−7^, *n* = 9 model fits. **g**, Anatomy of the NH2H units projecting onto the HBO in one model: the highest-flow sources carrying 90% of that input, 1,422 units across 24 regions, of which the 200 highest-flow per region are drawn. Dot color, region; dot size, that unit’s flow onto the HBO; *n* in each label, candidate units in that region before the display cap. The 12 regions used in **h** are labeled. Dorsal view, oriented as in **a** (A, anterior; R, right). **h**, Behavioral impact of silencing these upstream units region by region, each model lesioning its own complete candidate set without the display cap of **g**. The 12 regions are fixed in advance by the cross-model ranking of normalized regional flow. Behavioral impact, the fraction of steps whose action label differs from a matched intact model under the two unilateral stimuli. Regions ordered by decreasing mean impact: M2 0.52, Hr 0.39, and PT 0.28, with the remaining nine between 0.23 and 0.06. **i**, Cumulative within-hindbrain (H2H) absolute effective flow across units, ranked by incident flow within each model. H2H edges have both endpoints in anatomical prefix H, and each splits its flow equally between source and target. Black, all H2H units; purple, the HBO under the same ranking; both share the total H2H flow as denominator. Cumulative fraction 0.9 is reached at 7,678 ± 52 units. **j**, Normalized effective flow per neuron for the HBO against the non-HBO units of **i**, with the conventions of **f**. The within-model ratio is 5.52 ± 0.38-fold (range 4.83–6.05; 9 of 9 fits). One-sided paired *t*-test, HBO > non-HBO; ^***^*P* = 4.66 × 10^−11^, *n* = 9 model fits. **k**, Anatomy of the H2H units receiving direct HBO output in one model: 7,619 candidates across 27 regions, of which the 200 highest-flow per region are drawn. Dot size, the HBO flow that target receives; other conventions as in **g**. Dorsal view, oriented as in **a** (A, anterior; R, right). The 12 regions used in **l** are labeled. **l**, Behavioral impact of silencing these downstream units region by region, with the conventions of **h**. R5 and R7 lead at 0.89 each, followed by R4 0.83, R6 0.67, and R8 0.66; all eight rhombomeres outrank the four remaining targets, which fall from 0.23 (IO) to 0.09 (MVN). Symbols refer to the raw *P* values reported in the corresponding panel; **d** reports consistent-sign counts alongside its floor-limited *P* value.

We then presented these neurons with the withheld phototaxis stimulus. Under an asymmetric version that reverses the bright side each half-cycle, a direction-selective subset of the HBO alternated in antiphase and locked to the stimulus (Supplementary Fig. 5b,c). A direction decoder trained on the fish’s real turning and rotation conditions and then frozen read the bright side from the model’s SPN activity on held-out cycles at 86.2 ± 15.7% balanced accuracy (Fig. 5c). The recovered population carried the same turning signal that phototaxis is known to produce.

This rhythm was the oscillator’s own, not an echo of the input. Driven by a symmetric flash on a fixed 12-step cycle carrying no left–right bias, the two halves kept alternating regardless (Supplementary Fig. 5d,e), and the oscillator held its own pace: its period ran 2.494 ± 0.314 times the stimulus period (Supplementary Fig. 5f). Keeping its own period rather than copying the flash makes the rhythm endogenous, generated inside the network. An endogenous rhythm need not be rigid, though. Measured against the oscillator’s own phase, a symmetric flash produced oppositely phased responses in the left and right halves (Fig. 5b), the mark of a drive that advances or delays the rhythm depending on when it arrives, and sweeping the stimulus period from 10 to 60 steps pulled the oscillator into step over a limited middle band (Supplementary Fig. 5g; Supplementary Note 6). A rhythm that runs on its own yet locks to input within a limited band is exactly the mechanism described in the larva^12^; here it appeared in a model that never saw phototaxis.

Whether this population tracked the turn or set it can be tested directly, and effective flow indicated where to intervene. For each stimulus direction we drove the HBO units carrying most of the signed output flow toward that direction’s motor readout, for five steps, with an input matched to the sign of each unit’s own response. Scored over the five following undriven steps, the perturbation moved the left and right action proportions in the predicted direction in every one of the nine models, under both the left and the right stimulus (Fig. 5d). Driving the oscillator therefore biased the model’s steering.

An oscillator that entrains to light and drives a turn must be wired into the brain twice over: it has to receive the visual drive that entrains it and reach the motor stages that carry out the turn. Effective flow traced both, and on each side the HBO was disproportionately connected. Of the flow entering the hindbrain, cerebellum, and spinal cord from outside them, the HBO units drew 3.20 ± 0.46-fold more per neuron than the rest of that territory (Fig. 5e,f); within the hindbrain proper the margin was wider still, 5.52 ± 0.38-fold (Fig. 5i,j). Neither pathway was local. The sources carrying 90% of the entraining drive spread across 24 regions (Fig. 5g), and silencing them one region at a time cost behavior in graded fashion, led by M2 (mean impact 0.52), Hr (0.39), and PT (0.28) (Fig. 5h). The units carrying the oscillator’s direct output spread across 27 hindbrain regions (Fig. 5k), including the stages that move the eyes and body; silencing those cost more, with all eight rhombomeres outranking every other target and R5 and R7 highest (0.89 each; Fig. 5l). The oscillator therefore sits on the through-line from vision to movement: it gathers a broadly distributed light drive that entrains it and hands the result to the hindbrain motor stages that turn the fish.

These results converge on one point. From a model fit to other conditions and never shown phototaxis, an untrained stimulus recovered the phototaxis oscillator on every measure we applied: the neurons, sitting where they belong in the hindbrain; their dynamics, an endogenous antiphase rhythm that entrains to light; the behavior, a turning bias driven by the same population within the fitted model; and the circuit around it, a distributed input pathway that carries the entraining light and a hindbrain output pathway that carries the turn.

## Discussion

A synaptic wiring diagram gives every model neuron an identity to inherit. z-dBrain assembles that identity from two sources that already exist. A cell-type atlas^7^ fixes which populations may connect and whether each connection excites or inhibits; the larva’s own brain-wide activity and fictive motor output^8^ decide which of those connections carry weight. Anatomy alone does not fix what a network computes^39,40^, and a fit to activity alone leaves no circuit to interrogate. Under both constraints the result is a working digital brain, closed from sensation through whole-brain neural activity to fictive motor output and behavior, in which each of its 70,515 recurrent units stands for a recorded neuron and every connection carries a direction, a sign, and an anatomical justification. Its internal organization matched the larva’s wherever we could check it: the response profiles and somata of the populations that accumulate motion evidence^10,29^, and a hindbrain population, defined under a bias-free condition, that entrained to light and biased turning under a stimulus withheld from training^12^. It is also a platform for mechanism discovery. Any unit or connection can be silenced, driven, or cut, so manipulations impractical in a living larva can be applied at every site. Each of the three computations we examined resolved into the circuit its behavior depends on: a small set of relay neurons for optomotor gain adaptation, a distributed retina-to-hindbrain pathway for evidence accumulation, and the hindbrain oscillator itself for phototactic steering.

Two families of whole-brain model each give up one half of the structure–function division. Structure-first models inherit a connectome, so neurons, transmitters, and projections keep their biological identity, and the wiring itself delineates sensorimotor transformations^6^ and predicts neural activity^17,41^; they need a synapse-resolution map to begin^13–16^, which is why they exist for invertebrates^4,5^ and not for vertebrates, whose reconstructions remain fragments of local circuits^18,19^. Activity-first models forecast brain-wide dynamics accurately from recordings alone^8,42,43^ but carry no internal circuit to interrogate. Individualized whole-brain modeling exists already at the scale of regions, where virtual brain models fit one patient’s structural connectivity and predict how a seizure spreads through that person’s brain^44^, but their nodes are regional summaries. z-dBrain holds both halves at the scale at which circuits compute. A synaptic wiring diagram is therefore not necessary for cellular-resolution whole-brain modeling. The unit of such modeling need not be the species.

We modeled the single neuron coarsely in order to hold a whole brain at cellular resolution, and the model stays coarse where its data are coarse. Its state variable is compared directly with Δ*F*/*F* with no observation model between them, so the fitted time constants absorb indicator kinetics along with neuronal ones, and with one network step per imaging volume it carries no sub-second dynamics. That is workable for computations running over tens of seconds, which is what we examined, and it places spike timing, subthreshold dynamics, and fast neuromodulation out of reach. The behavior is fictive, motor-nerve activity and the actions decoded from it rather than a larva exchanging forces with water. And the fit rests on one animal, so it shows individualized whole-brain modeling to be feasible without separating what is shared across larvae from what belongs to this one; the model ensemble measures fitting reproducibility, not variability between fish. Richer neuron and synapse models, an explicit indicator model, and fits across animals would each extend the reach without changing the route.

Nothing in the route is peculiar to zebrafish. It needs a mesoscopic connectivity map for the topology^7^, brain-wide recording for the internal dynamics, a paired motor readout for the output, and gradient-based optimization at scale to couple them^25,26^. All four exist for mammals, at a coarser grain in larger brains. The mouse has a mesoscale projection atlas^45^ and recordings that already pair brain-wide neural activity with behavior^46,47^. The macaque has a weighted, directed map of its cortical areas^48^ and probes that read thousands of neurons across many areas at once^49^. In humans the connectivity is macroscale^50^, the grain at which individualized whole-brain models already run^44^. A synaptic map of an individual brain is available for none of them, and will not be soon. That asymmetry is the case for building these models now, one animal at a time, at whatever grain the constraints allow. What such a model changes is the cost of a hypothesis: a claim about whole-brain computation can be tested a thousand ways in the model before a single animal is touched, and the model names which of the thousand is worth doing at the bench.

## Methods

### Whole-brain calcium-imaging dataset

We fit the model to the ZAPBench whole-brain recording of a single larval zebrafish^8^. A larva at 6 days post-fertilization, expressing a nuclear-localized GCaMP calcium indicator, was imaged by light-sheet microscopy^22^ during fictive behavior in a visual virtual-reality apparatus, yielding 71,721 segmented neurons sampled at one volume every ~0.9 s for about two hours (7,879 time steps). Per-neuron activity is the segmentation-mask-averaged fluorescence after elastic frame-to-frame alignment, normalized as Δ*F*/*F*; traces were not spike-deconvolved. The same larva viewed nine visual conditions, GAIN, DOTS, FLASH, TAXIS, TURNING, POSITION, OPEN LOOP, ROTATION, and DARK. We adopted the benchmark’s contiguous temporal split within each condition (70% train, 10% validation, 20% test) unchanged. Two further segments were withheld from training: the entire TAXIS condition, used for the out-of-distribution generalization test, and a 66-step rightward-motion segment of the DOTS condition, so that the rightward-motion responses examined in the decision analyses (Random-dot motion decision task) are not a fit to recorded rightward-motion data. Two concurrently recorded bilateral fictive motor-nerve channels (fltch0, fltch1) provide the motor target, from which four discrete behaviors (left, right, up, stop) are read. Of the 71,721 segmented neurons, 1,206 are retinal ganglion cells (RGCs), annotated by visual inspection of their positions in the recording: 261 on the left and 945 on the right. We modeled the remaining 70,515 non-RGC neurons as one rate unit each; these are the neurons scored in the prediction benchmark. The RGCs instead form the model’s visual-input population. We kept all 1,206 recorded RGC units and added 739 supplemental units on the left and 55 on the right, giving 1,000 input units per eye and 2,000 in all. The supplemental coordinates were sampled within the retina of the corresponding eye, and the coordinates of all 2,000 units were then rescaled against the atlas RGC neurons; the rescaled units entered reference-neuron matching and pruning-label assignment alongside every other unit (Connectivity individualization and model training), and edges leaving a retinal unit fall to the non-quota retention rule whatever that label is. All 2,000 RGC units receive the CNN drive, and no recorded RGC trace serves as a prediction target. The model therefore comprises 72,515 units: the 70,515 recorded non-RGC neurons, the 1,206 recorded RGC units, and the 794 supplemental units.

### Reference mesoscopic whole-brain connectome

The structural prior is a single-cell morphological atlas of the larval zebrafish nervous system, reconstructed from sparse labeling and registered to a common brain, together with its cell-type-level inferred connectome^7^. We call this atlas coordinate frame the *reference space*, in contrast to the *functional space* of the ZAPBench individual and its model network. Of the atlas’s 19,425 reconstructed neurons, 13,815 are morphologically classified and carry one of three neurotransmitter identities: glutamatergic *vglut2a/2b* (9,340 neurons, excitatory) and GABAergic *gad1b* (3,359) and glycinergic *glyt2* (1,116, both inhibitory). Within each class, neurons of shared soma position, dendritic morphology, and axonal projection define subclasses (348, 164, and 88, respectively; 600 in total). Atlas neurons carrying no subclass annotation are not discarded: the reference pool drawn on later for matching and candidate generation admits labeled and unlabeled neurons alike (Connectivity individualization and model training). We summarized the annotated neurons’ cell-level inferred connections as a directed 600 × 600 subclass connection-probability matrix. For a source subclass *A* and target subclass *B*,

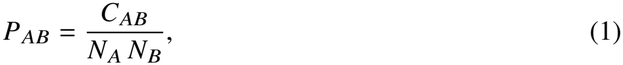

where *C*_*AB*_ is the number of reconstructed edges from *A* to *B* and *N*_*A*_ and *N*_*B*_ are the neuron counts of the two subclasses, so that *P*_*AB*_ is the empirical probability that a neuron drawn from *A* forms a directed connection onto a neuron drawn from *B* (Fig. 1b–d). Two atlas-derived priors enter the model and should not be conflated. The cell-level directed connections of the reference connectome are what generate the candidate edges (Connectivity individualization and model training). The matrix *P* is a population-level statistic: its entries *P*_*AB*_ set the subclass-pair retention quotas that constrain pruning, and *P* itself supplies the reference against which the fitted network is compared (Fig. 2a). Neither is the synaptic adjacency matrix of any individual fish.

### Registration of recorded neurons to the reference atlas

The reference atlas and the functional (ZAPBench) neurons are different cells in different coordinate frames, so we transformed the recorded somata non-rigidly into the reference atlas frame before transferring any wiring rule, starting from a coarse alignment with iBrAVE^51^. We benchmarked the registration against a generic baseline by the three-dimensional overlap of the two point clouds, their axial marginal distributions, and the nearest-neighbor distance from each ZAPBench neuron to the atlas (Supplementary Fig. 1a,b).

The registered coordinates then support two mappings that a single subclass assignment would conflate. The first matches functional neuron *i* to a set *ℛ*_*i*_ of up to five reference neurons, which may span several subclasses and which generates that neuron’s candidate connections (Connectivity individualization and model training). The second gives it one pruning label *l*_*i*_, computed under additional brain-region, left–right side, and distance conditions and used only to set retention quotas; a neuron meeting none of those conditions is left unlabeled. The registration procedure and the spatial parcellation are given in Supplementary Note 1, the pruning-label rule in Supplementary Note 2.

### Subclass parcellation and subclass-level connectivity statistics

To map subclass-scale anatomical statistics into functional space, where they constrain connectivity refinement, we treated the 600 subclasses as a parcellation of brain space (Fig. 1e). Each location *x* accumulates an inverse-square similarity to every atlas neuron of a subclass, 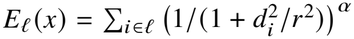, where *d*_*i*_ is the distance from *x* to the *i*-th neuron of subclass *l* (here *r* = 1, *α* = 1), and is assigned to the subclass of greatest *E*_*l*_. We compared this energy rule against two alternatives, assignment by smallest mean distance and by smallest single-point distance, on a two-dimensional grid for visualization and on the full three-dimensional point cloud for connected-component statistics; the energy rule gave the highest region purity, the highest owner-label point density per unit volume, and the closest match between a label’s point count and its assigned volume (Supplementary Fig. 1c,d). The parcellation carries each subclass-pair statistic *P*_*AB*_ (Eq. 1) onto the corresponding pair of functional regions (Fig. 1f). During refinement, a candidate edge whose endpoints carry pruning labels (*l*_*i*_, *l*_*j*_) = (*a, b*) competes within that ordered pair for a retention quota set by *P*_*ab*_ (Connectivity individualization and model training), and *P* supplies the reference statistic for the connectivity comparison of Fig. 2a. The candidate edges themselves follow the cell-level directed connections between the reference neurons matched to *i* and to *j*.

### Whole-brain model architecture

The model maps a visual stimulus to brain-wide activity and a motor command in one differentiable system (Fig. 1a). A convolutional neural network (CNN) front-end encodes each visual frame and drives 2,000 retinal ganglion cell (RGC) units (1,000 per hemisphere), which inject this drive into a recurrent excitatory–inhibitory network of one unit per recorded non-RGC neuron (70,515 units) coupled by ~10^7^ connections; a readout of the spinal projection neuron (SPN) units produces the two-channel fictive motor output. Each unit carries a fixed assigned excitatory or inhibitory sign, and the sign and presence of every candidate connection follow the atlas-derived anatomical prior rather than being unconstrained free parameters.

### Retinal CNN front-end

The visual front-end is a convolutional neural network that maps each stimulus frame to the feedforward drive *u*, which enters the recurrent network through the input weights *W*^in^ (Eq. 2) and is delivered to the RGC units. It stands in for retinal processing, converting the raw stimulus into the drive the modeled brain receives. The two eyes are encoded separately, each processing a stack of the 11 most recent 32 × 32 single-channel frames through four 3D convolutional blocks and a perceptron head onto that hemisphere’s 1,000 RGC units. The two encoder outputs populate the 2,000 RGC units that inject *u* into the recurrent network. The layer specification is given in Supplementary Note 2.

### Single-neuron dynamics

Each unit *i* carries a continuous activity state *r*_*i*_ on the scale of the fluorescence-derived activity used for training; it is not interpreted as a directly observed firing rate. Its dynamics are governed by

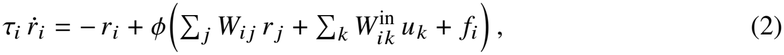

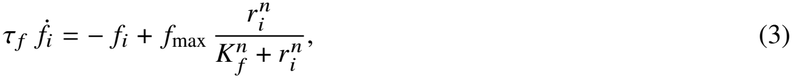

where *W*_*ij*_ is the recurrent weight from unit *j* (its sign fixed by the presynaptic class), *u* is the CNN drive entering through *W*^in^, *ϕ*(*x*) = max(0, *x*) is a rectified linear (ReLU) nonlinearity, and *τ*_*i*_ is a per-unit time constant. The last term *f*_*i*_ is a phenomenological per-unit slow state driven by activity: it relaxes with time constant *τ*_*f*_ toward a saturating Hill function of the unit’s own activity state *r*_*i*_ with exponent *n* = 1, half-maximum *K* _*f*_ = 10, and ceiling *f*_max_ = 10, so that *f*_*i*_ relaxes toward 10 *r*_*i*_/(10 + *r*_*i*_), stays in [0, 10), and grows under sustained activity. Both time constants, the per-unit activity timescale *τ*_*i*_ and the slow-state timescale *τ*_*f*_, are trained by gradient descent. The dynamics were integrated with the exponential-Euler scheme at a fixed step Δ*t* matched to the temporal resolution of the neural-activity recording.

Because *τ*_*f*_ ≫ *τ*_*i*_, *f*_*i*_ gives each unit a phenomenological slow, activity-dependent state that the fast activity variable alone cannot hold, supplying an effective timescale for the integrator, evidence-accumulation, gain-adaptation, and oscillator computations. It is not a direct model of presynaptic facilitation or of a specific ionic current. The term adds a single learned time constant *τ*_*f*_ (with *f*_max_ = *K* _*f*_ = 10 and *n* = 1), so it enters the differentiable rollout without materially enlarging the parameter count. Supplementary Note 2 discusses possible biological sources of slow dynamics, the interpretation limits of this abstraction, and its modeling precedent.

### Motor readout and behavioral decoding

Training uses a linear motor readout that takes the activity of the spinal projection neuron (SPN) units^24^ and maps it directly to the two recorded fictive motor-nerve channels (Eq. 9). Its purpose is to feed the recorded fictive motor signal into training as auxiliary supervision, so that the recurrent dynamics are constrained by motor output as well as by neural activity. This in-training readout is not the final behavioral decoder for the decision and phototaxis analyses.

For a more accurate and interpretable behavioral estimate we fit sparse linear readouts after training. Writing 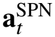 for the SPN activity at step *t* and **ŷ**_*t*_ = (*ŷ*_*t*0_, *ŷ*_*t*1_) for the two predicted fictive motor-signal channels, the external behavioral readout is

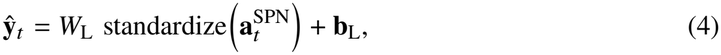

with *W*_L_ estimated by *l*_1_-penalized (Lasso) regression at regularization strength *α* = 10^−4^. The standardization parameters and Lasso coefficients are frozen after fitting and reused unchanged on new visual conditions, control experiments, and perturbation experiments. Neither readout is fit on the real DOTS or TAXIS behavioral condition; both use the non-target real conditions GAIN, FLASH, TURNING, POSITION, OPEN LOOP, ROTATION, and DARK. The phototaxis readout uses only these conditions. The decision readout adds synthetic 50%-coherence leftward and rightward DOTS samples to sharpen its sensitivity to direction; these take their directional amplitudes from the real ROTATION condition rather than from the recorded DOTS fictive motor signal, and their construction is given in Supplementary Note 2. This procedure is therefore a fit on non-target real conditions transferred to the decision or phototaxis condition, rather than a fit on held-out conditions. Phototaxis direction decoding (Fig. 5c) uses a third, separate classifier, an *l*_2_-penalized logistic regression fit on the TURNING and ROTATION conditions alone; it is defined in Phototaxis generalization and oscillator analysis and is not one of the two Lasso readouts above.

To assess how well model activity supports discrete behavioral categories, we first defined step-wise four-class labels from the recorded fictive motor signal. With *y*_*t*0_ and *y*_*t*1_ the two recorded channels, the left–right channel difference and the overall output magnitude are

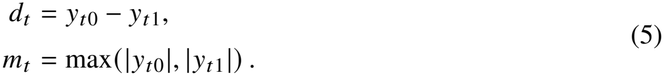

The turn threshold *τ*_turn_ and stop threshold *τ*_stop_ are configurable parameters set from the distribution of the recorded fictive motor signal. Over the set *T* of recorded steps used to define the labels we took the median absolute channel difference and the 10th percentile of the output magnitude,

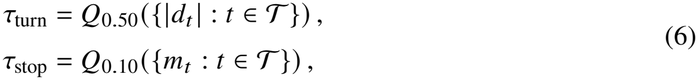

which for these data give *τ*_turn_ = 0.067049 and *τ*_stop_ = 0.025024. A step with *d*_*t*_ > *τ*_turn_ is first marked left and one with *d*_*t*_ < −*τ*_turn_ right, with all remaining steps marked up, the bilaterally balanced forward-swim category; the stop rule is then applied, rewriting any step with *m*_*t*_ < *τ*_stop_ as stop, so stopping takes precedence over direction. These left, right, up, and stop labels serve as the experimental behavioral labels and stay fixed across all model fits and stimulus conditions.

We then learned a four-class behavioral decoder from model SPN activity: a multinomial logistic regression taking the step’s SPN activity as input and the experimental discrete labels as supervision, with input features standardized on the training set and the same transform applied to the test set, at inverse regularization strength *C* = 1. Discrete behavioral accuracy compares predicted and experimental labels step by step (Fig. 2h). The four labels are not equally frequent within a condition, so the baseline these accuracies must clear is that condition’s majority-class rate rather than the 25% chance level of the four-way choice.

We evaluated the continuous two-channel output by Pearson correlation against the recorded motor-nerve activity over a full within-condition rollout, with the nine conditions concatenated into one trace rather than scored separately (*r* = 0.523 ± 0.012, mean ± s.d. across the nine model fits; Fig. 2g).

### Connectivity individualization and model training

The subclass parcellation and the reference connectome give an anatomical prior at the scale of cell populations, not the neuron-level wiring diagram of this larva. To search inside the space that prior allows, we matched each functional neuron to a set of reference neurons, generated candidate connections along the cell-level directed connections of the reference connectome, and kept the candidates consistent with the individual’s own calcium activity (Fig. 1g).

The reference pool comprises the 18,193 atlas neurons with soma coordinate *Y* ≤ 958, both those carrying a morphological subclass label and those carrying none. Writing *K*_ref_ for the largest number of reference neurons matched to one functional neuron (here *K*_ref_ = 5), matching returns for functional neuron *i* a set *ℛ*_*i*_ with |*ℛ*_*i*_ | ≤ *K*_ref_. This set serves only to generate candidate connections. The single subclass label that later sets pruning quotas is a separate assignment, defined in Supplementary Note 2.

Matching uses the same inverse-square spatial energy as the parcellation. A labeled reference neuron is eligible if it lies in the same brain region and on the same left–right side as the functional neuron and within a maximum matching distance *d*_pair_ (here *d*_pair_ = 50). Among the eligible subclasses we kept the ten of highest energy, discarded any below 10% of the highest, drew a subclass with probability proportional to its energy, and drew a reference neuron within it under a Gaussian distance weight of scale *σ*_pair_ (here *σ*_pair_ = 15). Reference neurons without a subclass label form a second pool under the same region, side, and distance conditions. If neither pool returned a match we dropped the region constraint, keeping the side constraint and the *d*_pair_ limit; for functional neurons still unmatched we kept only the side constraint, dropped the distance limit, and took the *K*_ref_ nearest reference neurons. Matches from all sources were pooled, deduplicated, and thinned at random to at most *K*_ref_, giving *ℛ*_*i*_. Each candidate graph repeats the matching and the sampling below under its own random seed.

For every cell-level directed connection *u* → *v* of the reference connectome we collected the functional neurons matched to its source, {*i* : *u* ∈ *ℛ*_*i*_}, and those matched to its target, {*j* : *v* ∈ *ℛ* _*j*_}, then sampled functional connections independently within the resulting Cartesian product. The sampling rate follows the type of the presynaptic reference neuron: *p*_RGC_ for retinal ganglion cells and *p*_other_ for all others (here *p*_RGC_ = 0.10 and *p*_other_ = 0.01). The higher retinal rate keeps the visual input well covered across candidate graphs and successive refinement stages, which stabilizes individualization. Functional connections supported by more than one reference connection were merged into one edge, and self-connections were removed.

Within a candidate graph, the presynaptic sign of functional neuron *i* is the majority excitatory or inhibitory class among *ℛ*_*i*_, with ties broken at random. Across all freshly drawn candidate graphs of one individualization run we then took a second majority vote over each functional neuron’s sign, and set every candidate graph’s whole outgoing row to this consensus sign *σ*_*i*_ ∈ {−1, +1} before iterative training. Direction and *σ*_*i*_ stay fixed from there on; individualization decides only which candidates survive and how large their trainable magnitudes become.

Let 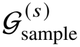 be the candidate graph freshly drawn at refinement stage *s*. The first stage optimizes that graph directly; each later stage takes the union of the graph retained by the previous stage with the new draw,

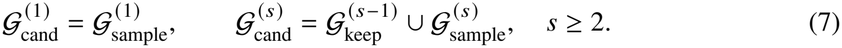

Over a window of *T* steps, let *Â*_*t n*_ and *A*_*tn*_ be the predicted and recorded activity of neuron *n* at step *t* and *N*_nr_ the set of non-retinal neurons; the neural-activity loss is the mean absolute error (MAE) over these neurons,

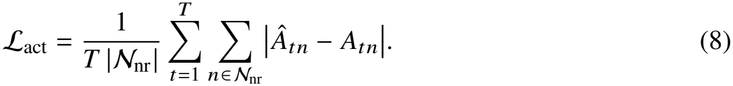

The behavioral readout keeps the predicted activity of the spinal projection neuron (SPN) units through a fixed mask **m**_SPN_ and maps it to the two fictive motor-signal channels with a trainable linear map,

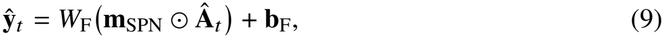

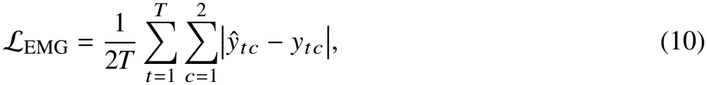

which combines with the activity term through a weight λ_EMG_,

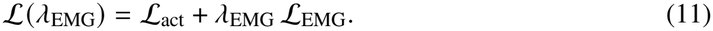

Individualization sets λ_EMG_ = 0, so candidate connections are selected on the activity fit alone. Once the topology is fixed, model training sets λ_EMG_ = 0.1, lets the motor-signal term enter the gradient, and takes the best checkpoint by validation non-retinal activity MAE.

Each stage’s candidate graph is trained briefly and then thinned by a connection score: edges consistent with the individual’s activity are kept and the rest pruned, while connection direction and E/I sign stay fixed throughout. Each stage ran one training shot: 5 epochs with Adam and a cosine-annealing learning rate (initial rate 5 × 10^−4^, batch size 8), with connection selection taken at the checkpoint of lowest validation non-retinal activity MAE. Writing 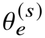 for the trainable parameter of candidate edge *e* at that checkpoint, the selection score is its magnitude,

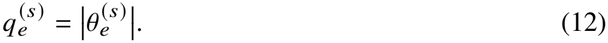

An edge’s effective weight is 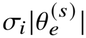 for presynaptic neuron *i*, so edges rank by their trained effective magnitude rather than by the raw connectome weight, an instantaneous gradient, or a separate behavioral-loss contribution.

Pruning preserves subclass-scale anatomical statistics. For this purpose alone, each functional neuron also carries a single subclass label, assigned by the same inverse-square energy rule but restricted to subclasses of the same brain region and left–right side; a neuron failing this test is left unknown. A candidate edge whose two endpoints both carry a known label, and whose presynaptic neuron is not retinal, competes within its ordered label pair for a quota set by the pair’s connection probability and by the counts of the two labels among the functional neurons; the highest-scoring candidates fill the quota. Edges lacking a known label at either end, together with every edge from a retinal presynaptic neuron, form a separate non-quota set with its own retention rule. Supplementary Note 2 gives the label rule, the quota, the non-quota retention rule, and a sweep of the reference-neuron pool size. The graph retained at stage *s* is the union of the edges kept across all ordered label pairs (*a, b*) with the edges kept from the non-quota set,

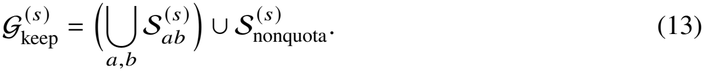

We ran 30 refinement stages and took the graph retained at the tenth, 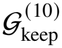, as the individualized topology for model training; Fig. 2a–d tracks all 30 stages.

In model training the individualized connection directions, candidate topology, and E/I signs no longer change; only the effective magnitudes of the retained connections are optimized. The convolutional visual front-end, the sparse recurrent connections, the single-neuron dynamics, and the motor readout were trained jointly end to end on the differentiable rollout using the BrainPy/BrainX ecosystem^25–28^, whose JAX/XLA backend supplies backpropagation through time and sparse event-driven operators for recurrent networks of this size. The forward rectified nonlinearity is *ϕ*(*x*) = max(0, *x*); to preserve gradient flow through the long recurrent rollout, its backward derivative uses a smooth SiLU-shaped surrogate^52^ (Supplementary Note 2). Training used the joint objective at λ_EMG_ = 0.1, Adam with a cosine-annealing learning rate (initial rate 5 × 10^−4^), a batch size of 8, and gradient clipping by global norm at 1.0, for up to 50 epochs with early stopping (patience 10). Each window initialized the recurrent state from the recorded activity at its start, rolled out 32 steps, and took the recorded next-step activity as step-by-step supervision. This procedure refines the sampled anatomical scaffold into an individualized effective-connectivity network of roughly 10^7^ connections that jointly fits neural activity and behavioral output under fixed topology and sign constraints.

The steps above build one individualized model. We ran individualization three times independently, each run completing 30 refinement stages and contributing its own stage-10 topology, and trained each of the three topologies three times, giving an ensemble of nine models. Every model carries its own recurrent connectivity, trained parameters, rollouts, and behavioral readouts. Unless stated otherwise, every analysis reported here pools these nine models with equal weight and gives errors as s.d. across them.

### Whole-brain prediction benchmarking

We benchmarked forecasting against the ZAPBench suite^8,43^. Given up to four time steps of history, the model predicts the next 32 steps of activity for the 70,515 non-RGC neurons, scored by grand-average MAE (mean absolute error averaged over neurons, conditions, and horizon) and reported at horizons of 1, 4, 8, 16, and 32 steps (Fig. 2e). We compared against the benchmark baselines, the univariate linear and TiDE models, the multivariate TSMixer, the Time-Mix variant (TSMixer without feature mixing), and the U-Net video model, together with the benchmark’s stimulus and mean baselines. The same error was also resolved by condition and by horizon (Supplementary Fig. 2a,b). The same protocol applied to the held-out TAXIS condition (Fig. 2f).

### Network analysis

We compared the refined network to the reference connectome across the refinement stages (Fig. 2a,b). Functional neurons were assigned to subclasses by maximum similarity, giving a functional connection-probability matrix that we compared to the atlas matrix by Pearson correlation over corresponding entries. We also computed the Jensen–Shannon divergence between the two matrices after removing their diagonals and normalizing the finite non-negative connection probabilities to distributions. We summarized topology by the small-world index *σ* = (*C*/*C*_rand_)/(*L*/*L*_rand_), where *C* and *L* are the clustering coefficient and mean shortest-path length of the functional network and *C*_rand_, *L*_rand_ are those of an Erdős–Rényi network matched in size and edge density; nonzero directed connections were reduced to an undirected binary graph without self-loops and *C* and *L* were estimated on its largest connected component, taking the reference connectome as the comparison.

#### *In silico* lesion

All unit states, model outputs, and learned connection weights are accessible in the trained digital brain, allowing reproducible causal manipulations under exactly matched initial states and stimulus conditions. For each lesion experiment, we ran the same model in parallel under intact and lesioned conditions and compared the resulting neural activity, continuous motor output, or discrete behavioral readout. The lesion was restricted to the specified units or connections, with all other model parameters and external inputs held fixed. These experiments therefore estimate the necessity of the lesioned component within the fitted model.

We used two modes of *in silico* lesion: ablation and perturbation. Ablation models the functional loss caused by strong silencing or cell-removal manipulations in wet-lab experiments, such as optogenetic inhibition, chemogenetic inhibition, or laser ablation. For unit ablation, the recurrent activity of each targeted unit was set to zero at every time step, preventing it from propagating activity downstream. For connection ablation, the corresponding elements of the learned recurrent weight matrix were set to zero, disabling the specified source-to-target edges. Perturbation models the application of unstructured exogenous drive to a target population, as in optogenetic activation or noise stimulation. At every time step, we added a perturbation current sampled from a Gaussian distribution (mean 0.3, s.d. 0.03) to the input-drive term of each targeted unit.

The lesion effect quantifies the functional change in the lesioned condition relative to the matched intact condition and was defined from the task-relevant behavioral or neural phenotype. For the gain optomotor response, we asked whether swim-bout power could still distinguish the low- and high-gain blocks after lesioning. We first calculated the absolute low–high gain gap after lesion onset in the intact and lesioned conditions:

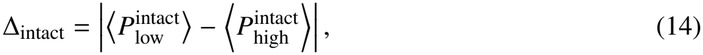

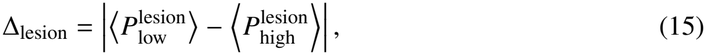

where *P* denotes swim-bout power at each time step or trial, and angle brackets denote the mean over the corresponding gain block and repeated trials. The lesion effect for the gain optomotor response was then

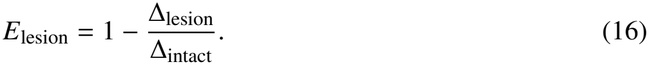

Thus, *E*_lesion_ = 0 indicates that low- and high-gain conditions remain as well separated as in the intact model, whereas *E*_lesion_ = 1 indicates complete loss of this separation. Negative values indicate that the low–high gain separation increased after lesioning.

### Effective flow analysis

The fitted digital brain gives direct access to every unit state and every learned recurrent connection, allowing us to ask which explicit edges carry a task-relevant perturbation toward a specified output. We defined *effective flow* (EF) as a trajectory-conditioned edge attribution. EF is related in spirit to effective-connectivity approaches such as dynamic causal modeling^53^, but here the model and its weights are already fixed; EF instead attributes realized recurrent edge currents along matched trajectories. EF is not an activity correlation and not a ranking of connection weights alone: an edge receives high flow only when the perturbation changes its presynaptic activity, the trained connection transmits that change, and the postsynaptic drive has downstream leverage on the chosen objective. The adjoint derivation, task-specific settings, relationship to dynamic causal modeling, and interpretation limits are given in Supplementary Note 3.

For each analysis we ran a matched pair of model trials from the same initial state: a reference trial and a perturbation trial that differed only in the imposed experimental drive. Let *r*_*i*_ (*t*) denote the continuous activity output of unit *i*. The perturbation-induced response was measured as the finite difference between the two full nonlinear rollouts,

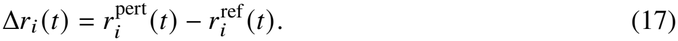

The finite difference Δ*r*_*i*_ (*t*) already includes all transformations upstream of unit *i*, including sensory encoding and recurrent propagation.

We then chose a differentiable scalar objective *J* that represented the response to be explained. In the optomotor gain analysis, *J* was the channel-averaged fictive motor output summed over an analysis window *T* of the perturbation trial,

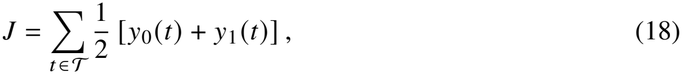

where *y*_0_ and *y*_1_ are the two fictive motor-signal channels. At each step, unit *j* receives total drive

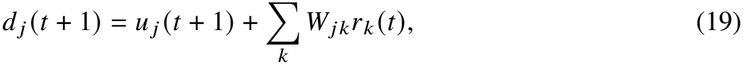

where *u* _*j*_ (*t* + 1) is the feedforward drive and *W*_*jk*_ is the trained recurrent weight onto target unit *j* from source unit *k*. Differentiating *J* backward along the perturbation trajectory gives the sensitivity of the objective to this postsynaptic drive,

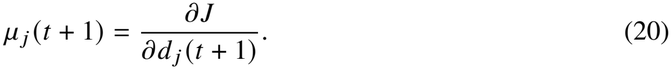

This sensitivity includes all downstream paths from the drive into unit *j* at time *t* + 1 to the future objective; therefore an edge can have nonzero EF even when its target does not connect directly to the motor readout.

For each trained recurrent connection *i* → *j*, the instantaneous effective flow was

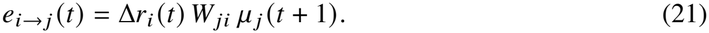

Thus EF couples the perturbation-recruited source response, the explicit recurrent weight, and the downstream relevance of the postsynaptic drive. We summarized each edge over the analysis window by its mean absolute flow and signed flow,

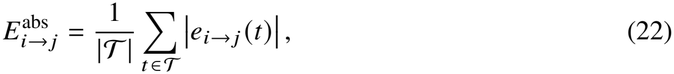

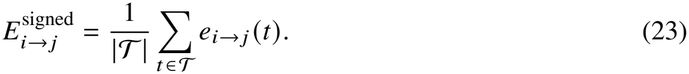

Edges were ranked by *E*^abs^, which prevents contributions of opposite sign at different times from cancelling, whereas the sign of *E*^signed^ gives the net direction of the edge’s action on *J*.

To summarize flow through units or projections, we restricted EF to a specified edge set and summed absolute flow by source or by target (Supplementary Note 3). Source aggregation identifies units that broadcast flow into a projection, whereas target aggregation identifies convergence bottlenecks. Whole-brain incident flow for a unit was the sum of *E*^abs^ over all incoming and outgoing recurrent edges. Ordering units by the relevant aggregate and taking its cumulative fraction gave the number of units required to capture a chosen fraction of visual-entry, motor-output, or whole-brain incident flow.

EF is a local, first-order attribution around the perturbation trajectory: Δ*r*_*i*_ is obtained from full nonlinear rollouts, whereas μ _*j*_ is a gradient evaluated along the perturbation trajectory. It scores an edge’s participation in transmitting a task-relevant change, not a conserved share of the output difference or an anatomical connection.

### Closed-loop optomotor gain adaptation

In the optomotor paradigm a fish holds station against a drifting grating while the apparatus scales the visual feedback that each swim bout produces^9^. During end-to-end training, the real fish’s two-channel fictive motor signal was one of the model’s supervised targets. After training, we inferred swim power from the visual velocity recorded with the experimental behavior and fitted a simple linear mapping from the two fictive motor channels to swim power. This mapping closed the loop from neural activity to fictive motor output, swim power, and visual velocity: at each step, the model’s fictive motor output was converted to swim power, which specified the visual velocity of the grating subsequently presented to the model (Fig. 3a). In the gain experiment, the swim-power-to-visual-velocity multiplier could therefore be varied over any range. We compared the model-derived swim power with the corresponding quantity derived from the recorded fish under low and high gain (Fig. 3a). The recorded data contain only the low-gain (1.0) and high-gain (2.0) multipliers; after training, we swept the multiplier from 1.0 to 2.0 and measured swim power as a function of gain (Fig. 3b). To compare brain-wide dynamics, we projected whole-brain activity onto its principal components and took the speed of the population-state trajectory (PCA speed), averaged over the nine alternating low-/high-gain blocks of the GAIN condition, for the recorded fish and the closed-loop model (Fig. 3c). We also lesioned regions implicated in the optomotor response (Pr, M2, rostral and intermediate hypothalamus [Hr, Hi], posterior tuberculum [PT], and rhombomeres R1, R2, R7 and R8, with random units and non-optomotor regions as controls) by ablation or perturbation and scored each by its lesion effect (Fig. 3d; Supplementary Fig. 3a), using the lesion modes and metric defined in In silico lesion.

To identify the edges that carry gain adaptation, we ran a paired visual–velocity step assay from a shared quiet initial state and scored each recurrent edge by effective flow as defined above. The base trial was driven by white-noise visual velocity and elicited almost no swimming, resembling the high-gain dynamics. The matched step trial began with the same white-noise visual velocity and then received a period of higher visual velocity, eliciting a large fictive motor output resembling the low-gain dynamics. Both trials used the same initial state and identical noise input, thereby controlling these sources of variation. We then computed effective flow as described in Effective flow analysis, assigning each edge an importance score for transmitting the visual-velocity change from the base to the step trial into the corresponding fictive motor change. We ranked edges by effective flow and visualized the sparse edges explaining 80% of visual-entry and motor-output flow, classifying them as visual-entry (RGC-to-other), motor-output (other-to-SPN), or intermediate (Fig. 3h; Supplementary Fig. 3d). We defined relay hubs as the ~37 non-RGC, non-SPN units of greatest total incident flow, which together carried 30% of the whole-brain incident flow (Fig. 3e; Supplementary Fig. 3b,c). Aggregating visual-entry flow by target and motor-output flow by source gave the cumulative coverage curves and the units capturing 50 and 80% of each side’s flow (Fig. 3f,g). To test necessity, we lesioned each group (relay hubs; visual-entry targets and motor-output sources at 50 and 80% coverage) by zeroing the corresponding units, re-ran the recorded low- and high-gain trials, and scored the lesion effect of the resulting low- and high-gain swim-power distributions. We summarized the regional composition of these key groups (Fig. 3i) and correlated each region’s incident effective flow with its ablation effect (Fig. 3j).

### Random-dot motion decision task

Following the random-dot paradigm of the behaving larva^10^, both eyes received a 32 × 32-pixel field of red 4 × 4-pixel dots at 30% density with a 457-ms lifetime, moving at 24 px s^−1^. Coherence was 0, 25, 50, 75, or 100%, with 20 cycles of 80 steps per coherence, 10 in each direction. Steps 1–20 and 61–80 of each cycle were nonmotion phases and steps 21–60 the motion phase. Activity analyses used one complete 8,000-step DOTS rollout per model; input ablation and effective flow instead ran from 10 initial states per model drawn from the dark interval at the end of the recording, with the baseline, stimulus, and intervention conditions started independently from the same history. A 66-step rightward-motion segment of the recorded DOTS condition was withheld from training (Whole-brain calcium-imaging dataset), so the model’s rightward-motion responses scored below were never fit. Behavior used the frozen decision SPN Lasso of Motor readout and behavioral decoding, whose two continuous outputs give the direction score *d*_*t*_ = *ŷ*_*t*0_ − *ŷ*_*t*1_ and convert to left, right, up, and stop by the fixed rules of Eq. 6. Direction-decoding accuracy was computed in consecutive 10-step windows: within each coherence and window we scored the fraction of leftward stimuli called left and of rightward stimuli called right, then averaged the two directions with equal weight (Fig. 4a).

We classified each non-retinal unit by correlating its condition-mean activity at 100% coherence against the left-like and right-like reference traces of the evidence-integrator (EI), dynamic-threshold (DT), and motor-command (MC) classes; the best-matching of the six templates set the unit’s class and preferred direction, and a correlation of 0.5 was required for membership. The strict EI, DT, and MC populations used in the flow and projection analyses additionally required a rhombomere 1–3 label and agreement between template direction and anatomical hemisphere. Their candidate upstream sources are the units receiving direct retinal input within the thalamus, pretectum, posterior tuberculum, and midbrain, each scored left-selective, right-selective, or nonselective by the template criterion of Supplementary Note 4 (Fig. 4g). To ask which of these channels carries directionality, we ran each model in four connectivity states, intact and with the same-selective, opposite-selective, or nonselective inputs onto every qualifying EI, DT, and MC target zeroed in a single joint mask, and measured the resulting drop in each target’s preferred-minus-nonpreferred activity, normalized by the number of edges that mask removed (Fig. 4h).

Effective flow for this task took 0% coherence as the reference trial and 100% coherent leftward and rightward motion as the two perturbation trials, with the direction readout of the frozen Lasso as the objective *J*, and averaged absolute flow over the two directions and the 10 initial states. Each edge’s flow was split equally between its source and target to give a per-unit incident flow; ranking units by this quantity gives the time-resolved flow traces and peak times of Fig. 4i,j, the cumulative coverage curves of Fig. 4k, and the high-flow set reaching 90% of the whole-brain total. Flow among these units was aggregated into directed population-to-population projections defined by functional class and brain region, and each model’s 50 highest-flow projections were lesioned one at a time; behavioral impact is the fraction of step-wise action labels changed relative to the matched intact model (Fig. 4l,m). The classification thresholds, the ablation and flow definitions, and the aggregation rules are given in Supplementary Note 5.

### Phototaxis generalization and oscillator analysis

The TAXIS visual condition takes no part in network training, so it tests the model’s generalization to phototaxis. Its background is a 0%-coherence dot field (dots-dark), and a unilateral red condition sets the full field of one eye to red while the other eye stays on dots-dark. Three rollouts serve different analyses: a bilateral-flash TAXIS, whose 12-step cycle ends in a single-frame full-field red flash, for the oscillator phase analysis; an asymmetric TAXIS (taxis-asym), whose 30-step cycle alternates left-red and right-red half-cycles, for direction decoding; and a combined-period TAXIS running blocks of 10, 20, 30, 40, and 60 steps in symmetric and asymmetric variants, for the period comparison.

Hindbrain oscillator-like units (HBOs) are defined in a separate bilateral dots-dark rollout, independently in each model and fixed before any later analysis. We built a left-minus-right reference signal from the most strongly anti-correlated pairs of active hindbrain units spanning the midline, then scored every active hindbrain unit by its correlation with that reference, assigning positively correlated units to the left HBO and negatively correlated units to the right HBO, at most 1,000 per side (Fig. 5a). To measure the oscillator’s visual response as a function of its own phase, we took the instantaneous phase of the left-minus-right HBO difference from its Hilbert transform, extrapolated the free-running phase to each flash arrival, and subtracted the free-running from the flash-evoked rate of change of population activity within each phase bin (Fig. 5b). Phototaxis direction was read by a frozen SPN decoder, an *l*_2_-penalized logistic regression fit on the real TURNING and ROTATION conditions, whose per-model zero point was recentered on the midpoint of its left-red and right-red calibration scores before evaluation on held-out taxis-asym cycles (Fig. 5c).

To test whether the HBO drives the turn, we used effective flow to select, in each model and each direction, the HBO units whose outgoing signed flow toward the direction readout carried 60% of that direction’s total positive HBO flow, then injected a constant ±1 exogenous drive whose sign matched each selected unit’s own natural activity change. The drive was applied over steps 1–5 of a unilateral red trial and behavior was scored over the drive-free steps 6–10, with the nine models as the paired statistical unit (Fig. 5d). The remaining panels apply absolute effective flow in two scopes: non-hindbrain-to-hindbrain (NH2H) edges, whose flow is assigned in full to the hindbrain target, and within-hindbrain (H2H) edges, whose flow is split equally between source and target. In each scope we ranked units by flow to obtain cumulative coverage curves and the unit count reaching 90% of the scope total (Fig. 5e,i), compared the HBO’s normalized flow per neuron against the non-HBO units of the same scope (Fig. 5f,j), and took the 12 highest-scoring regions among the HBO’s upstream sources and downstream targets (Fig. 5g,k). Each of those regions was then lesioned in turn by zeroing the output of its candidate units and scored by the fraction of action labels changed relative to the matched intact run (Fig. 5h,l). Beyond the regions named above, these panels use the atlas abbreviations ventral thalamus (VT), dorsal thalamus (dTh), tegmentum (T), torus semicircularis (TS), periventricular cell layer and neuropil layers of the optic tectum (PL, NL), optic tract and accessory optic system (OTAOS), inferior olive (IO), medial vestibular nucleus (MVN), dorsal motor nucleus of the trigeminal nerve (nVd), and facial nerve motor nucleus with its octavolateralis efferent neurons (nVIIc). The stimulus construction, oscillator definition, decoder calibration, perturbation rule, flow scopes, and lesion metric are given in Supplementary Note 6.

### Statistics and reproducibility

Group comparisons of the three spatial-partition methods used two-sided Mann–Whitney *U* tests pairwise and the Kruskal–Wallis test across all three; associations were quantified by Pearson correlation with linear regression. The random-dot and phototaxis analyses take the nine models of Connectivity individualization and model training as their paired statistical unit and use one-sided paired *t*-tests and one-sided paired Wilcoxon signed-rank tests, with Holm correction applied within each stated family of tests. All nine models are fits to the same single recording, so these tests ask whether an effect reproduces across independent connectome draws and training runs; they do not sample biological variability, and their *P* values therefore support no inference about zebrafish beyond this individual. Nor are the nine independent of one another: they are three independently sampled topologies trained three times each, so fits sharing a topology are correlated, and treating all nine as exchangeable paired units understates the uncertainty that a fully nested analysis would report. The same caution applies to associations pooled over functional classes within fits, such as the flow-timing correlation of Fig. 4j, whose 27 points are three classes within each of the nine fits. A one-sided paired Wilcoxon signed-rank test at *n* = 9 cannot return a value below 1/2^9^ = 0.00195; where a comparison reaches this floor we report the number of model fits showing a consistent sign alongside the floor value. Paired *t*-tests over the nine fits are reported as exact *P* values, but at *n* = 9 the normality of the paired differences cannot be checked and the far *t* tail is a parametric extrapolation the design does not resolve. The evidence therefore rests on the effect size and its spread across the nine fits, and on the count of fits sharing the effect’s sign where we report that count, rather than on the tail probability itself. Confidence intervals on the direction-gradient slopes come from a joint moving-block residual bootstrap over the 500 rank bins, in which all ten curves share one set of block indices per resample. Sample sizes (*n*) denote the units of each analysis (neurons, connected regions, stimulus cycles, or independently trained models) and are given with each result; error bands and bars are s.d. unless stated otherwise. Throughout the main text, the figures, and the Supplementary Information, significance symbols denote ^*^*P* < 0.05, ^**^*P* < 0.01, and ^***^*P* < 0.001, and n.s. denotes *P* ≥ 0.05; each figure states which test its symbols refer to. Reproducibility was assessed across the nine models.

## Data availability

The whole-brain calcium-imaging recordings, visual stimuli, fictive motor-nerve traces, and behavioral annotations used to fit and evaluate the model are part of the public ZAPBench benchmark^8^ (https://google-research.github.io/zapbench/). The reference mesoscopic connectome of single-neuron morphologies is from Du et al.^7^. The fitted connectivity, trained model outputs and the source data behind each main and supplementary figure will be deposited in a public repository on acceptance.

## Code availability

All model code, training scripts, and analysis notebooks that reproduce the results of this paper will be released upon acceptance. The model is built on the open-source BrainX ecosystem for differentiable brain simulation^25–28^ (https://github.com/chaobrain/brainx). Trained model weights will be made publicly available upon acceptance; a pre-release archive is available from the corresponding author on request.

## Acknowledgements

We thank Xiao Liu (HHMI Janelia Research Campus) for discussions and for processing the ZAPBench data, and Minghao Wang for writing the initial code. This work was supported by Brain Science and Brain-like Intelligence Technology - National Science and Technology Major Project (2021ZD0204500, 2021ZD0204502), the National Natural Science Foundation of China (32321003, 32671468 and 32400937), Shanghai Municipal Science and Technology Major Project (2025SHZDZX025D03 and 25511102500), and Shanghai Municipal Commission of Economy and Informatization (2025-GZL-RGZN-BTBX-02005).

## Author contributions

J.D. and C.W. conceived the study and supervised the research. Y.Z., Y.Q., and G.L. built the model and performed the analyses. X.D. contributed the reference single-neuron morphology atlas. Y.L. took part in extensive discussions and coordinated the project. C.W. and J.D. wrote the paper, with input from all authors. All authors discussed the results and commented on the paper.

## Competing interests

The authors declare no competing interests.

## Notes

### Competing Interest Statement

The authors have declared no competing interest.

