## Supplemental Note for "An individualized digital zebrafish brain linking sensory input, neural dynamics, and behavior"

[1]School of Advanced Interdisciplinary Sciences, University of Chinese Academy of Sciences, Beijing 101408, China.
[2]Institute of Neuroscience, State Key Laboratory of Brain Cognition and Brain-Inspired Intelligence Technology, Center for Excellence in Brain Science and Intelligence Technology, Chinese Academy of Sciences, Shanghai 200031, China.
[3]University of Chinese Academy of Sciences, Beijing 100049, China.
[4]Guangdong Institute of Intelligence Science and Technology, Zhuhai 519031, China.
[5]The Hong Kong Polytechnic University, Hong Kong SAR, China.
[6]Shanghai Artificial Intelligence Laboratory, Shanghai 200232, China.
[†]Equal contribution.
[*]Correspondence should be addressed to: wangchaoming@gdiist.cn, forestdu@ion.ac.cn.


#### Contents


1 Registration of ZAPBench neurons to the reference atlas . . . S2
2 Model and training details . . . S4
3 Effective flow analysis . . . S7
4 Direction selectivity of RGC-downstream units . . . S10
5 Random-dot motion decision analyses . . . S12
6 Phototaxis and hindbrain oscillator analyses . . . S16
Supplementary Figures . . . S22

#### Supplementary Note 1

#### Registration of ZAPBench neurons to the reference atlas

The whole-brain model takes its connectivity rules from a reference mesoscopic connectome of single neurons reconstructed and registered to a common larval-zebrafish brain[1]. The ZAPBench neurons[2] are different cells, segmented in the coordinate frame of their own light-sheet recording. Before a wiring rule can pass from the atlas to the model, the two neuron sets must share one coordinate system. We registered the ZAPBench somata into the atlas frame and then assigned each registered neuron to an atlas subclass; Supplementary Fig. 1 documents both steps.

##### Spatial registration of recorded somata

We coarsely aligned the ZAPBench soma point cloud to the standard atlas brain with iBrAVE[3] at its default settings. All subsequent steps operated on the soma coordinates and on sampled atlas-region surfaces, never on anatomical image volumes. Somata in the two retinas, the olfactory structures, and selected peripheral ganglia were held out of the main point-cloud fit and registered separately.

For the main point cloud, we manually selected $m = 23$ pairs of homologous landmarks at corresponding extrema of the atlas-brain surface and the ZAPBench convex hull along the three coordinate axes, as well as at the forebrain–midbrain and midbrain–hindbrain boundaries. An atlas-to-data affine transformation $F(\mathbf{p}) = A\mathbf{p} + \mathbf{t}$ was estimated by minimizing the sum of squared Euclidean distances between paired landmarks,

$$(\widehat{A}, \widehat{\mathbf{t}}) = \underset{A,\mathbf{t}}{\arg\min} \sum_{j=1}^{m} \left\| A\mathbf{a}_j + \mathbf{t} - \mathbf{b}_j \right\|_2^2 .$$

We densely sampled the atlas-region surfaces and propagated the samples through $F$. For each soma, we found the nearest transformed surface sample by Euclidean distance using a KD-tree and subtracted its forward displacement from the soma coordinate, producing a surface-derived local displacement correction.

After the local pullback, we projected the registered ZAPBench and connectome point clouds onto the $YZ$ plane and fitted one reference line to each projection by orthogonal least squares. For a ZAPBench soma with $YZ$ coordinate $\mathbf{u}_i = (y_i, z_i)^\mathsf{T}$, let $\mathbf{q}$ be a point on the fitted reference line, $\mathbf{n}$ its unit normal, and $\boldsymbol{\Delta}$ the subsequent translation in the $YZ$ plane. We transformed the signed normal distance $d_i$ according to

$$\begin{aligned}
d_i &= \mathbf{n}^\mathsf{T}(\mathbf{u}_i - \mathbf{q}), \\
\mathbf{u}_i^{\mathrm{axis}} &= \mathbf{u}_i + [\lambda(d_i) - 1] d_i \mathbf{n} + \boldsymbol{\Delta}, \\
\lambda(d_i) &= \begin{cases} \lambda_+, & d_i > 0, \\ \lambda_-, & d_i < 0, \\ 1, & d_i = 0. \end{cases}
\end{aligned}$$

We used $\lambda_+ = 0.619$ and $\lambda_- = 0.585$. This transformation preserved the $X$ coordinate and line-parallel component, while $\boldsymbol{\Delta}$ aligned the central axes of the two point clouds. We then applied a global affine transformation from an oblique parallelepiped defined by two anatomical control planes to the target axis-aligned bounding box. The excluded anatomical structures were registered separately to their corresponding atlas surfaces using axis-wise centroid and extent matching followed by the same nearest-surface displacement procedure.

We judged registration quality by the agreement of the overall point-cloud distributions, of the brain-region outlines, and of the alignment in the anteroposterior–dorsoventral ($YZ$) plane.

We benchmarked this registration against a generic alignment (Supplementary Fig. 1a). As a three-dimensional point cloud, the registered ZAPBench somata (red) overlap the atlas neurons (black) more closely under our procedure than under the generic one, and their marginal distributions along the $X$, $Y$, and $Z$ axes agree more tightly. As a single-number measure of fit we computed, for each ZAPBench neuron, the Euclidean distance to its nearest atlas neuron (Supplementary Fig. 1b). The distribution concentrates at small distances, and its 90th percentile of 20 $\mu$m bounds the residual offset for all but the most peripheral neurons; smaller nearest-neighbor distances mean closer agreement between the two sets.

#### Assignment of registered neurons to atlas subclasses

Registration places each ZAPBench neuron in the atlas frame but does not say which subclass it belongs to. Because a subclass occupies a characteristic region of space, we assigned each location to the subclass it most resembles, accumulating an inverse-square similarity to every atlas neuron of that subclass,

$$E_\ell(x) = \sum_{i \in \ell} \left( \frac{1}{1 + d_i^2/r^2} \right)^{\alpha},$$

where $d_i$ is the distance from location $x$ to the $i$-th neuron of subclass $\ell$ (here $r = 1$, $\alpha = 1$), and took the subclass of greatest $E_\ell$ (the energy rule; Fig. 1e).

We compared the energy rule against two simpler assignments, by smallest mean distance (average distance) and by smallest single-point distance (nearest point). On a two-dimensional grid around a representative label and its ten nearest neighbors the three rules carve visibly different territories (Supplementary Fig. 1c). On the full three-dimensional cloud (600 subclasses, 13,815 neurons) we labeled each voxel by its owning subclass and measured the coherence of the resulting regions by 6-connected component analysis (Supplementary Fig. 1d). The energy rule produced the purest regions (mean purity 0.96, against 0.94 for nearest point and 0.22 for average distance), the highest density of owner-label neurons per unit volume, and the closest agreement between a subclass’s neuron count and the volume assigned to it (Pearson $r = 0.78$, against 0.50 and $-0.08$). We therefore used the energy rule to place registered ZAPBench neurons into atlas subclasses, from which the regional connection probabilities follow (Fig. 1f). Two later steps reuse this rule for different ends and should not be conflated. Candidate connections are generated from the set $\mathcal{R}_i$ of reference neurons matched to functional neuron $i$ (Connectivity individualization and model training); the single subclass label $\ell_i$ defined below sets the label-pair quotas that constrain pruning. A candidate connection is never drawn from the regional probability attached to $\ell_i$.

#### Supplementary Note 2

#### Model and training details

The Methods define the model architecture, the single-unit dynamics, the behavioral readouts, and the staged connectivity individualization. This note gives the specifications and rules omitted there: the retinal encoder layers, the motivation and interpretation limits of the slow activity state, the synthetic targets used to fit the decision readout, the label-pair quotas and non-quota retention rule that govern connection pruning, and the surrogate gradient used in training.

##### Retinal encoder architecture

Each eye's stack of the 11 most recent $32 \times 32$ single-channel frames (Retinal CNN front-end) passes through four 3D convolutional blocks (channels 32, 64, 128, and 128; $3 \times 3$ spatial kernels and no striding across frames), each combining layer normalization and a swish nonlinearity ($x\,\sigma(x)$). At this input size only the second block downsamples space, by stride 2, and only blocks two through four carry a $1 \times 1 \times 1$ residual shortcut. A spatial global average pool reduces the result to three temporal summaries, the mean over frames, the last frame, and the last-minus-first difference, which a three-layer perceptron with two 128-unit hidden layers maps to that hemisphere's 1,000 RGC units.

##### Rationale and limits of the slow activity state

The variable $f_i$ is a phenomenological slow, activity-dependent state layered on each unit's fast relaxation ($\tau_f \gg \tau_i$); it is not intended as a literal model of synaptic facilitation or of any specific ionic current. Several biological mechanisms can generate slow history dependence: residual presynaptic calcium can transiently raise release probability[4], activity-dependent intrinsic currents can sustain graded excitability[5,6], and recurrent positive feedback can maintain persistent circuit activity[7]. These studies motivate the existence of slow neural timescales but do not directly validate Eq. 3 in larval zebrafish. Slow variables are also used phenomenologically in rate and working-memory models[8,9]. Here $f_i$ integrates unit $i$'s own activity state through a saturating Hill function and feeds back as additional drive that relaxes when activity falls. This effective timescale is useful for computations associated in larval zebrafish with integrator and persistent-activity circuits[10,11], evidence accumulation and dynamic thresholding[12,13], optomotor gain adaptation[14], and the hindbrain oscillator[15]. The Hill nonlinearity bounds the added drive, and the term adds one learned time constant $\tau_f$ (with $f_{\max} = K_f = 10$ and $n = 1$). Until an explicit spiking and calcium-observation model or direct physiological constraints are added, $f_i$ should therefore be interpreted as an effective model state rather than an identified cellular mechanism.

##### Synthetic targets for the decision readout

The synthetic samples of the decision readout (Motor readout and behavioral decoding) take their directional behavior from the real ROTATION condition. We first pooled the recorded two-channel fictive motor signal of the leftward and rightward rotation epochs to obtain the typical output amplitude of each direction, and defined a nondirectional baseline as the mean of the two. During the motion phase of 50%-coherence DOTS we then set the mean of the channel matching the stimulus direction to the corresponding rotation template and held the other channel at baseline, with both channels centered on baseline outside the motion phase. Writing $s$ for the direction and $q_t$

for the motion-phase indicator, this gives a step-specific two-channel mean $\boldsymbol{\mu}_{s,q_t}$ and the synthetic target

$$\mathbf{y}_t^{\text{syn}} \sim \mathcal{N}\left(\boldsymbol{\mu}_{s,q_t},\ \sigma_{\text{syn}}^2 I\right). \tag{S1}$$

Each sampled two-channel target is paired with the model's SPN activity at the same coherence, direction, and step and added to the decision Lasso training set. The synthetic data thus preserve the real directional fictive motor amplitudes of rotation behavior while introducing step-to-step variability through Gaussian sampling; they are not a direct fit to the recorded DOTS fictive motor signal.

##### Label-pair quotas and non-quota-edge retention

The reference-neuron set $\mathcal{R}_i$ of the Methods (Connectivity individualization and model training) generates candidate edges and nothing else. Imposing the $600 \times 600$ subclass connection probabilities during pruning needs a different object: a single subclass label $\ell_i$ per functional neuron, computed once per individualization run and held fixed across its refinement stages.

The pruning label follows the same inverse-square energy rule as the spatial parcellation, with three restrictions. Only known subclasses that occur in the functional neuron's brain region and appear in the $600 \times 600$ reference probability matrix compete. Sides are split at $X \leq 320$ and $X > 320$, and a competing subclass's energy is accumulated over its same-side reference neurons with $Y \leq 958$. That energy counts only if the subclass's nearest reference neuron lies within a label-matching distance $d_{\text{label}}$ (here $d_{\text{label}} = 15$). The neuron takes the subclass of largest valid energy as $\ell_i$; if no subclass passes the region, side, and distance tests, $\ell_i$ is unknown and the neuron's edges fall to the non-quota set below.

At refinement stage $s$, a candidate edge $e = (i, j)$ whose endpoints carry known labels $\ell_i = a$ and $\ell_j = b$, and whose source $i$ is not a retinal neuron, joins the candidate set $\mathcal{E}_{ab}^{(s)}$ of the ordered label pair $(a, b)$. Let $P_{ab}$ be the reference connectome's connection probability from subclass $a$ to subclass $b$, $n_a^{\text{up}}$ the number of non-retinal functional neurons with source label $a$, $n_b^{\text{down}}$ the number of functional neurons with target label $b$, and $\eta_{\text{pair}}$ a quota-scaling parameter. The pair's target retention count at this stage is

$$K_{ab}^{(s)} = \min\left\{\left|\mathcal{E}_{ab}^{(s)}\right|,\ \max\left[0,\ \text{round}\left(\eta_{\text{pair}}\, P_{ab}\, n_a^{\text{up}}\, n_b^{\text{down}}\right)\right]\right\}, \tag{S2}$$

with $\eta_{\text{pair}} = 0.1$. Inside $\mathcal{E}_{ab}^{(s)}$, edges inherited from the previous stage and edges introduced at this one are ranked together by $q_e^{(s)}$ and the top $K_{ab}^{(s)}$ are kept,

$$\mathcal{S}_{ab}^{(s)} = \text{Top}_{K_{ab}^{(s)}}\left(\mathcal{E}_{ab}^{(s)}; q^{(s)}\right). \tag{S3}$$

An inherited known-pair edge therefore carries no protection of its own; it re-earns its place in the quota at every stage.

The non-quota set $\mathcal{U}^{(s)}$ collects the edges missing a known pruning label at one or both ends. To stabilize the iteration and keep the retinal drive out of quota fluctuations, every edge with a retinal presynaptic neuron also joins $\mathcal{U}^{(s)}$, even when both of its endpoints carry known labels, and retinal neurons are excluded from $n_a^{\text{up}}$. Writing $\mathcal{P}^{(s)}$ for the edges retained at the previous stage that are still present in the current candidate graph, the non-quota edges introduced at this stage are $\mathcal{U}_{\text{new}}^{(s)} = \mathcal{U}^{(s)} \setminus \mathcal{P}^{(s)}$.

New and inherited non-quota edges are filtered differently. The first stage has no inherited edges, so it keeps the top $\rho_{\text{new}}$ fraction of all of $\mathcal{U}^{(1)}$ by score. At later stages a newly introduced non-quota edge competes only within $\mathcal{U}_{\text{new}}^{(s)}$ and keeps the same top fraction there, whereas an inherited non-quota edge is re-scored against the score distribution of all current non-quota candidates and survives only if it reaches the $\tau_{\text{hist}}$ quantile of that distribution:

$$\mathcal{S}_{\text{nonquota}}^{(s)} = \text{Top}_{\rho_{\text{new}}}\big(\mathcal{U}_{\text{new}}^{(s)}; q^{(s)}\big) \;\cup\; \Big\{ e \in \mathcal{P}^{(s)} \cap \mathcal{U}^{(s)} : q_e^{(s)} \geq Q_{\tau_{\text{hist}}}\big(\{q_j^{(s)} : j \in \mathcal{U}^{(s)}\}\big) \Big\}, \tag{S4}$$

with $\rho_{\text{new}} = 0.03$ and $\tau_{\text{hist}} = 0.50$. The 3% fraction thus applies only to the non-quota edges introduced at the current stage, and the 50% quantile makes an inherited non-quota edge clear the median score of all current non-quota candidates. The stage's individualized graph is the union of $\mathcal{S}_{\text{nonquota}}^{(s)}$ with the edges kept across all known label pairs (Eq. 13).

We also asked how far individualization depends on the size of the reference-neuron pool used for reference-neuron matching and candidate-graph generation. The pool is drawn from the atlas morphology dataset of 19,425 reconstructed neurons, of which 13,815 carry a morphological subclass annotation and 5,610 carry none; the 13,815 annotated neurons are the ones that define the 600 subclasses and their connection probabilities quoted in the Methods. Restricting the pool to neurons with soma coordinate $Y \leq 958$ removed 1,232 neurons, 814 annotated and 418 unannotated, leaving 18,193 eligible for matching: 13,001 annotated with one of 586 of the 600 morphological subclasses, and 5,192 unannotated. The pool size $N$ thus counts every eligible neuron, annotated or not.

For each pool size we sampled neurons without replacement and held the sample fixed throughout a five-stage refinement run, sweeping $N$ = 2,000, 4,000, 6,000, 8,000, 10,000, 12,000, 14,000, 16,000, and the full pool ($N$ = 18,193). For each $N$ we recorded the training and validation loss over the five refinement stages of five epochs each, together with the recurrent parameter count after each stage (Supplementary Fig. 2c,d). Both losses fell as the pool grew, the training loss flattening beyond $N$ = 12,000 while the validation loss continued to drop to the full pool, and the number of recurrent connections retained after each stage rose with pool size, with the $N$ = 2,000 pool retaining the fewest throughout and pools of 6,000 and above converging into a single band.

#### Surrogate gradient

The forward rectified nonlinearity is $\phi(x) = \max(0, x)$; to preserve gradient flow through the long recurrent rollout, its backward derivative uses a smooth SiLU-shaped surrogate[16],

$$\begin{aligned} \frac{\partial \phi}{\partial x} &\approx \sigma(x) + (x + 1.67)\, \sigma(x)\big[1 - \sigma(x)\big], \\ \sigma(x) &= \frac{1}{1 + e^{-x}}. \end{aligned} \tag{S5}$$

#### Supplementary Note 3

#### Effective flow analysis

The Methods define effective flow (EF), including the matched trajectories, target objective, edge score, and temporal summary (Eqs. 17–23). Here we give the adjoint construction used to compute the downstream-sensitivity term, the source- and target-side aggregation rules, and the task-specific settings and interpretation limits. Throughout, $W_{jk}$ denotes the trained recurrent weight onto target unit $j$ from source unit $k$, as in Eq. 2. Two index conventions appear below: an uppercase $W$ is indexed target-first, as in the Methods, whereas the lowercase $w_{ij}$ of the task-specific equations is indexed source-first, so $w_{ij}$ is the weight of the edge $i \to j$.

##### Drive adjoint

To include the membrane-like state, facilitation variables, and any other internal variables, collect each unit's state into an augmented vector $\mathbf{z}_t$. The recurrent model advances as

$$\mathbf{z}_{t+1} = F(\mathbf{z}_t, \mathbf{d}_{t+1}), \tag{S6}$$

$$\mathbf{d}_{t+1} = \mathbf{u}_{t+1} + W\,\mathbf{r}(\mathbf{z}_t), \tag{S7}$$

where $(W\mathbf{r})_j = \sum_k W_{jk} r_k$. For a scalar objective accumulated over the analysis window,

$$J = \sum_{t \in \mathcal{T}} \ell_t(\mathbf{z}_t, \mathbf{y}_t), \tag{S8}$$

the state adjoint $\boldsymbol{\lambda}_t = \partial J / \partial \mathbf{z}_t$ follows the standard backward recursion

$$\boldsymbol{\lambda}_t = \frac{\partial \ell_t}{\partial \mathbf{z}_t} + \left( \frac{\partial \mathbf{z}_{t+1}}{\partial \mathbf{z}_t} \right)^{\top} \boldsymbol{\lambda}_{t+1}. \tag{S9}$$

The corresponding drive adjoint is

$$\boldsymbol{\mu}_{t+1} = \frac{\partial J}{\partial \mathbf{d}_{t+1}} = \left( \frac{\partial \mathbf{z}_{t+1}}{\partial \mathbf{d}_{t+1}} \right)^{\top} \boldsymbol{\lambda}_{t+1}. \tag{S10}$$

The drive adjoint $\mu_j(t+1)$ therefore includes every later recurrent path, unit nonlinearity, internal state transition, and readout dependence from drive into unit $j$ to the target objective. We evaluated it by reverse-mode differentiation along the perturbation trajectory. Combining this backward sensitivity with the forward finite difference from the two complete nonlinear rollouts gives the edge EF in Eq. 21; no separate linearization is used for the forward response.

##### Aggregation by source and target

To summarize flow through units or projections, we restricted EF to a specified edge set $\mathcal{P}_{P \to Q} = \{(i, j) \mid i \in P,\ j \in Q,\ W_{ji} \neq 0\}$ and aggregated absolute flow by source or target,

$$S_i^{P \to Q} = \sum_{j:(i,j) \in \mathcal{P}_{P \to Q}} E_{i \to j}^{\text{abs}}, \tag{S11}$$

$$T_j^{P \to Q} = \sum_{i:(i,j) \in \mathcal{P}_{P \to Q}} E_{i \to j}^{\text{abs}}. \tag{S12}$$

#### Task-specific settings

For gain optomotor adaptation, the perturbation trajectory was a paired visual-velocity step assay from a common quiet initial state. The reference and perturbation trials differed in visual velocity, and the RGC activity difference served as the entry into the recurrent brain. The target objective was the channel-averaged fictive motor output summed over the analysis window (Eq. 18). Visual-entry flow used RGC-to-brain edges and was aggregated by target unit; motor-output flow used brain-to-SPN edges and was aggregated by source unit. Relay hubs were the highest-incident-flow non-RGC, non-SPN units whose cumulative flow reached 30% of the whole-brain total. For visualization, visual-entry and motor-output edges were selected from the 50% flow cores and then restricted to edges explaining 80% of the flow within each selected projection. EF-identified units or edges were tested by finite lesions during matched low- and high-gain closed-loop trials.

For the random-dot decision task, the reference trial was 0% coherence and the perturbation trials were 100% coherent leftward and rightward motion from the same dark initial states, with the direction objective taken as the summed channel difference over the motion window and the opposite channel difference used for the two directions. Absolute flow was averaged over the two directions and the ten initial states. Each edge’s flow was split equally between its source and target, units were ranked by cumulative incident EF, and the high-flow set was taken as the units reaching 90% of the whole-brain total. Flow among these units was aggregated into directed population-to-population projections defined by brain region and functional class, with an edge counted in full when both endpoints lie in the high-flow set and at half weight when only one does. Each model’s 50 highest-flow projections were lesioned one at a time, behavioral impact was scored as the fraction of step-wise action labels changed relative to the matched intact model, and cross-model summaries used the projections entering every model’s top 50.

For the phototaxis oscillator analysis, EF was applied separately to the input and output sides of the hindbrain oscillator. Both sides used bilateral dots-dark as the reference trial and the two unilateral red-light stimuli as perturbation trials, averaged the network state over 100 matched dark initializations before computing the adjoint, and averaged absolute flow over the two stimulus directions. The two sides differ in edge scope and attribution rule. On the input side, non-hindbrain-to-hindbrain edges were retained and each edge assigned its full flow to its hindbrain target. On the output side, within-hindbrain edges were retained and each edge’s flow was split equally between source and target for incident-flow ranking. In both cases, finite region lesions were used to test the behavioral necessity of high-flow candidate pathways.

#### Relationship to dynamic causal modeling

Dynamic causal modeling (DCM) infers effective connectivity and observation parameters by fitting a generative state-space model to measured responses, with posterior uncertainty and model comparison[17]. EF also uses directed state dynamics, but it does not estimate connectivity or compare generative models: it conditions on an already fitted network with fixed weights and attributes the recurrent edge currents recruited along a specified pair of trajectories.

The two approaches therefore answer different questions. DCM asks which latent couplings best explain observed data under a chosen generative model. EF asks which explicit connections in this fitted digital brain participate in carrying a defined perturbation toward a chosen output. Calling EF an attribution, rather than an estimate of biological effective connectivity, preserves this distinction.

#### Interpretation and limitations

EF is a local, first-order attribution: $\Delta r_i(t)$ comes from full nonlinear rollouts, whereas $\mu_j(t+1)$ is a gradient along the perturbation trajectory. Strong nonlinear interactions or finite lesions can therefore produce effects that differ from the EF ranking. Because $\mu_j(t+1)$ includes all downstream paths, multiple edges along one causal chain can score highly; EF is a participation score, not a conserved decomposition of $\Delta J$. Cumulative EF fractions denote shares of absolute attributed flow within the chosen edge set, not fractions of behavior explained, and depend on the model, trajectories, objective, analysis window, and aggregation rule. We therefore used matched finite lesions to test the necessity of EF-identified candidates within the fitted model.

### Supplementary Note 4

### Direction selectivity of RGC-downstream units

We labeled each unit that receives direct retinal input as left-selective, right-selective, or nonselective, then intersected these units with the early visual regions of the thalamus, pretectum, and midbrain. This classification defines the direction-selective sources counted in Fig. 4g and masked in Fig. 4h, and the upstream edge composition of Supplementary Fig. 4b. The two steps are independent: selectivity is read from activity alone, and the region label is applied only afterward, so anatomy never enters the selectivity score.

Two distinct selectivity criteria appear in this work and should not be conflated. The template criterion below defines the direction-selective *sources* of Fig. 4g,h and Supplementary Fig. 4b. The regional map of Supplementary Fig. 4a instead uses a simpler threshold on the leftward-minus-rightward $z$-score difference at 100% coherence, calling a unit left-selective above $+1$ and right-selective below $-1$; that criterion is stated with the figure and is not used elsewhere.

#### RGC-downstream units

Reading the effective connectivity as source (row) onto target (column), we treated every unit whose region label contained *Retina* as a retinal (RGC) source, and every non-retinal unit that received at least one nonzero direct edge from such a source as an RGC-downstream unit. Applied without any anatomical restriction, this definition yielded 10,518–11,303 units across the nine models.

#### Template matching

For unit $i$, direction $d \in \{L, R\}$, and step $s$ in the 80-step cycle, we averaged the predicted full-coherence activity over all cycles $C_d$ of that direction and subtracted the pre-stimulus baseline (steps 1–20):

$$
\begin{aligned}
x_{i,d}(s) &= \underset{c \in C_d}{\mathrm{mean}}\, x_{i,c}(s), \\
\widetilde{x}_{i,d}(s) &= x_{i,d}(s) - \frac{1}{20} \sum_{s'=1}^{20} x_{i,d}(s').
\end{aligned}
$$

Concatenating the leftward and rightward traces gave a 160-dimensional response vector $\mathbf{v}_i = [\widetilde{\mathbf{x}}_{i,L}, \widetilde{\mathbf{x}}_{i,R}]$.

We matched $\mathbf{v}_i$ to two templates built from a smooth half-sine bump over the stimulus window (steps 21–60) and zero elsewhere,

$$
\begin{aligned}
q(s) &= \begin{cases} \sin\!\left(\pi \dfrac{s - 21}{39}\right), & 21 \le s \le 60, \\ 0, & \text{otherwise,} \end{cases} \\
\mathbf{T}_L &= [\mathbf{q}, \mathbf{0}], \\
\mathbf{T}_R &= [\mathbf{0}, \mathbf{q}],
\end{aligned}
$$

so the left template carries the bump only in the leftward half and the right template only in the rightward half. A template thus asks whether a unit gives a positive, stimulus-locked response to one direction, not merely which direction drives the larger mean activity.

We scored each unit by the Pearson correlations $r_{i,L} = \mathrm{corr}(\mathbf{v}_i, \mathbf{T}_L)$ and $r_{i,R} = \mathrm{corr}(\mathbf{v}_i, \mathbf{T}_R)$, and required the best-matching template to reach $r_{i,\mathrm{best}} = \max(r_{i,L}, r_{i,R}) \geq 0.5$ with a margin $\Delta r_i = |r_{i,L} - r_{i,R}| \geq 0.1$:

$$
\mathrm{class}(i) = \begin{cases} \text{left-selective,} & r_{i,L} \geq 0.5 \text{ and } r_{i,L} - r_{i,R} \geq 0.1, \\ \text{right-selective,} & r_{i,R} \geq 0.5 \text{ and } r_{i,R} - r_{i,L} \geq 0.1, \\ \text{nonselective,} & \text{otherwise.} \end{cases}
$$

The first threshold demands a genuine directional response; the second demands that the two directions be clearly separated. Because the scores are signed correlations, a unit strongly anti-correlated with a template is not counted as selective for that direction.

##### Anatomical intersection and analysis scope

We then intersected the classified units with the early visual regions by their region label: dorsal or ventral thalamus, pretectum, posterior tuberculum, or a midbrain region (label beginning with *M*). The intersection used no spatial coordinate and left the selectivity labels unchanged. Across the nine models it contained 8,261–8,906 units per model, comprising 604–2,407 left-selective, 1,011–2,855 right-selective, and 4,332–6,046 nonselective units, and served as the RGC-downstream source set for both the upstream-composition tally of Fig. 4g and the edge-removal analysis of Fig. 4h. For each EI, DT, and MC target $i$ we counted its directly presynaptic left-selective, right-selective, and nonselective RGC-downstream inputs ($N_{i,L}$, $N_{i,R}$, $N_{i,N}$) and reported the fractions

$$
\begin{aligned}
f_{i,L} &= \frac{N_{i,L}}{N_{i,L} + N_{i,R} + N_{i,N}}, \\
f_{i,R} &= \frac{N_{i,R}}{N_{i,L} + N_{i,R} + N_{i,N}}.
\end{aligned}
$$

These fractions are averaged over the targets of a class within each model and then pooled across the nine models, so bar height is the model mean and the error bars are the s.d. across models. Left- and right-preferring targets are pooled within each class.

#### Supplementary Note 5

#### Random-dot motion decision analyses

The Methods give the random-dot stimulus, the frozen decision readout, and the design of the analyses summarized in Fig. 4 (Random-dot motion decision task). Here we state the functional classification criteria, the selective-input ablation, the direction objective used for effective flow, and the aggregation rules behind those panels. Every quantity is computed within each of the nine models and only then pooled across models with equal weight. For input ablation and effective flow we drew 10 initial states per model without replacement from the dark interval $[7279, 7879)$ of the original trace, and started the baseline, stimulus, and intervention conditions independently from the same history.

##### Functional groups and selective upstream sources

For each non-retinal unit we correlated its condition-mean activity at 100% coherence with the left-like and right-like reference traces of the evidence-integrator (EI), dynamic-threshold (DT), and motor-command (MC) classes. The best-matching of these six templates set the unit's functional class and preferred direction, and units whose winning correlation reached 0.5 entered that class. The strict EI, DT, and MC populations additionally required an anatomical label in rhombomere 1, 2, or 3 and agreement between the template direction and the anatomical hemisphere, left-like for $X < 320$ and right-like for $X \geq 320$. In the whole-brain cumulative-flow and population-projection analyses, the unasterisked groups denote these strict sets; $\mathrm{EI}^*$, $\mathrm{DT}^*$, and $\mathrm{MC}^*$ are the complements of the strict set within each functional class, so asterisked and unasterisked groups are mutually exclusive and jointly exhaust the class. Units failing functional classification kept their anatomical population label.

An RGC direct non-retinal downstream unit is any non-retinal unit receiving at least one direct recurrent connection from a retinal unit. The selective-upstream analysis further restricted sources to the intersection of this set with the midbrain, posterior tuberculum and pretectum, and thalamus, covering the dorsal and ventral thalamus, pretectum, posterior tuberculum, and midbrain labels beginning with *M*. For each candidate source we took the 80-step mean trace under 100% coherent leftward and rightward motion, subtracted each condition's steps 1–20 baseline, built leftward and rightward reference templates from a half-sine bump $q(t)$ nonzero only over steps 21–60, and recorded the corresponding correlations $r_L$ and $r_R$. A source counted as selective when

$$
\begin{aligned}
\max(r_L, r_R) &\geq 0.5, \\
|r_L - r_R| &\geq 0.1,
\end{aligned}
\tag{S13}
$$

and was then classed left- or right-selective by the larger correlation, with all others nonselective. Relative to each target's preferred direction, a selective source is further labeled same-selective or opposite-selective.

##### Continuous direction code and upstream composition

To quantify the continuous direction code, each midbrain/PT/Th RGC-downstream unit's condition-mean activity was baseline-subtracted against the same condition's steps 1–20, $z$-scored over all of that unit's conditions and time points, and averaged over steps 21–60 to give a motion response.

Each model ranked its units independently by the leftward-minus-rightward response at 100% coherence and split the ranking into 500 equal-count bins. The predictor of the linear fit is the equally weighted mean, across models, of the unit count at the corresponding bin center, in units of $10^3$ neurons; activity for each direction and coherence was first pooled by bin within a model and then averaged across models with its standard error. Each of the ten cross-model mean curves was fit separately, with slope expressed as the $z$-score change per $10^3$ neurons.

For each strictly selected rhombomere 1–3 EI, DT, or MC target we read its direct upstream midbrain/PT/Th RGC-downstream sources from the recurrent connectivity and computed the fractions of left-selective, right-selective, and nonselective sources. Fractions were averaged over same-class targets within a model and then pooled across the nine models.

#### Selective input ablation and directionality loss

Each model was run in four connectivity states: intact, remove opposite, remove same, and remove nonselective. All three ablations are joint masks that zero, in one operation, the recurrent weights from sources of the given selectivity onto every qualifying EI, DT, and MC target. A target had to lie in rhombomeres 1–3, reach functional correlation $|r| \geq 0.5$, and have its preferred direction agree with its anatomical hemisphere.

Each connectivity state received 100% coherent leftward and rightward stimulation from the same 10 dark initial states. For each target, a fixed mean and population standard deviation were computed from the 1,600 intact activity values spanning 10 initial states, 2 stimulus directions, and all 80 steps; the intact state and all three masks share this $z$-score reference. Over steps 21–60, a target’s directionality under connectivity state $c$ is

$$D_i^{(c)} = \overline{z}_{i,\text{preferred}}^{(c)} - \overline{z}_{i,\text{nonpreferred}}^{(c)}, \tag{S14}$$

and the edge-count-normalized directionality loss for mask $c$ is

$$L_i^{(c)} = \left( D_i^{(\text{intact})} - D_i^{(c)} \right) \frac{10{,}000}{N_c^{\text{joint mask edges}}}, \tag{S15}$$

whose denominator is the total number of joint-mask edges actually removed for that model and mask. Each target was averaged over the 10 initial states first and then pooled within a model by class.

#### DOTS direction objective and effective flow

Whole-brain effective flow used 0% coherence as the baseline and 100% coherent leftward and rightward motion as the two stimuli, one complete 80-step cycle per condition and initial state. Flow was computed per initial state and stimulus direction and then averaged with equal weight over the two directions and the 10 initial states.

The direction-difference gradient of the frozen Lasso was converted from standardized space back to raw SPN activity space and embedded in the full recurrent neuron space. With motion window $\mathcal{W}$ spanning steps 21–60, the two direction objectives are

$$\begin{aligned} J_L &= \sum_{t \in \mathcal{W}} (\hat{y}_{t0} - \hat{y}_{t1}), \\ J_R &= \sum_{t \in \mathcal{W}} (\hat{y}_{t1} - \hat{y}_{t0}), \end{aligned} \tag{S16}$$

summed over the window. The two directions take opposite channel differences, so the adjoint sensitivity always expresses a contribution to the correct direction readout for the current stimulus.

Writing $v_{i,r}^{(s)}(t)$ for the membrane state of unit $i$ under initial state $r$ and stimulus $s$, the source-side output change relative to baseline $b$ is

$$\Delta r_{i,r}^{(s)}(t) = \mathrm{ReLU}\left(v_{i,r}^{(s)}(t)\right) - \mathrm{ReLU}\left(v_{i,r}^{(b)}(t)\right). \tag{S17}$$

With the network parameters frozen, $J_s$ was backpropagated along the full recurrent dynamics. With $w_{ij}$ the sign-preserving recurrent weight and $\lambda_{j,r}^{(s)}(t+1)$ the adjoint sensitivity of the objective to the next step’s target recurrent drive, the single-step signed effective flow of connection $i \to j$ is

$$q_{ij,r}^{(s)}(t) = \Delta r_{i,r}^{(s)}(t)\, w_{ij}\, \lambda_{j,r}^{(s)}(t+1), \tag{S18}$$

and the absolute effective flow is $|q_{ij,r}^{(s)}(t)|$. Averaging over the 40 source steps 21–60 and then over the two stimulus directions and 10 initial states gives the edge-level flow

$$\overline{F}_{ij} = \frac{1}{20} \sum_{r=1}^{10} \sum_{s \in \{L,R\}} \left[ \frac{1}{40} \sum_{t=21}^{60} \left| q_{ij,r}^{(s)}(t) \right| \right]. \tag{S19}$$

The next-step adjoint at source step 60 is zero, so time-resolved analyses use source steps 21–59, which carry a nonzero recurrent transition.

##### Time-resolved unit flow and peak timing

At each step an edge’s absolute flow is split equally between its source and target, so unit $i$ has instantaneous absolute incident flow

$$f_{i,r}^{(s)}(t) = \frac{1}{2} \sum_{j} \left| q_{ij,r}^{(s)}(t) \right| + \frac{1}{2} \sum_{j} \left| q_{ji,r}^{(s)}(t) \right|, \tag{S20}$$

an attribution that leaves the network’s total edge flow unchanged. Each unit was averaged over the two stimulus directions and 10 initial states and then temporally $z$-scored over source steps 21–59, $z_i(t) = (f_i(t) - \mu_i)/\sigma_i$; constant or non-finite traces were excluded from the temporal analysis. The strictly selected rhombomere 1–3 EI, DT, and MC units were averaged with equal weight by class within a model before the nine-model mean and between-model standard error (Fig. 4i).

To compare activity and flow timing we located, for each retained unit, the peak of its leftward and rightward 100%-coherence mean activity over motion steps 1–40 and the peak of its absolute incident flow over motion steps 1–39, taking the first occurrence of tied maxima. Unit peak times were then averaged arithmetically within each model and functional class, so each model contributes one point for EI, DT, and MC (Fig. 4j).

#### Whole-brain cumulative flow, projection aggregation, and lesions

Edge-level flow was attributed half to each endpoint,

$$F_i^{\text{neuron}} = \frac{1}{2}\sum_j \overline{F}_{ij} + \frac{1}{2}\sum_j \overline{F}_{ji}, \tag{S21}$$

and each model ranked its units by $F_i^{\text{neuron}}$ in decreasing order, taking its own whole-brain absolute flow total as denominator. All units and the six functional groups share one ranking and one whole-brain denominator. The nine models have equal unit counts, so cumulative curves were averaged pointwise on a common rank axis. The set reaching cumulative fraction 0.9 is

$$\begin{aligned} \mathcal{S}_m^{0.9} &= \{\pi_m(1), \ldots, \pi_m(K_m)\}, \\ K_m &= \min\left\{k : C_{m,\text{all}}(k) \geq 0.9\right\}, \end{aligned} \tag{S22}$$

with the cross-model cutoff summarized as a mean and sample standard deviation.

Population projections use each model's own $\mathcal{S}_m^{0.9}$. Connection $i \to j$ carries the inclusion coefficient

$$\eta_{m,ij} = \frac{1}{2}\left[\mathbb{I}(i \in \mathcal{S}_m^{0.9}) + \mathbb{I}(j \in \mathcal{S}_m^{0.9})\right], \tag{S23}$$

so an edge with both endpoints selected contributes its full flow and one with a single endpoint selected contributes half. With $P_m(i)$ the functional or anatomical population label of unit $i$, the directed projection flow is

$$F_{m,A\to B} = \sum_{i:P_m(i)=A} \; \sum_{j:P_m(j)=B} \eta_{m,ij}\, \overline{F}_{m,ij}. \tag{S24}$$

Each model selected its own 50 highest-flow directed population pairs. Lesioning projection $A \to B$ zeroed every connection of the full recurrent network with $P_m(i) = A$ and $P_m(j) = B$. Intact and lesioned runs used the same 10 dark initial states and 100% coherent leftward and rightward stimuli, and the frozen Lasso produced $10 \times 2 \times 40 = 800$ paired action labels over the motion steps. The behavioral impact of projection $A \to B$ in model $m$ is

$$B_{m,A\to B} = \frac{1}{800}\sum_{r,s,t} \mathbb{I}\left[\ell_{m,A\to B,r,s,t}^{(\text{lesion})} \neq \ell_{m,r,s,t}^{(\text{intact})}\right]. \tag{S25}$$

Cross-model summaries used the projections entering all nine models' top 50. Each such shared projection yields one behavioral impact per model, from which we computed the nine-model mean and between-model standard error; the same shared set defines the population-level directed network of Fig. 4m.

#### Supplementary Note 6

#### Phototaxis and hindbrain oscillator analyses

The Methods give the withheld TAXIS condition, the hindbrain oscillator, and the design of the analyses summarized in Fig. 5 (Phototaxis generalization and oscillator analysis). Here we state the stimulus construction, the oscillator definition and phase analysis, the frozen direction decoder, the sign-matched perturbation, and the flow scopes and lesion metric behind those panels. Each model uses its own hindbrain oscillator set, and unless stated otherwise errors are standard errors across the nine models.

##### TAXIS visual stimuli and trial structure

Both eyes receive a $32 \times 32$-pixel field; each network step carries 11 visual frames and consecutive steps are 914 ms apart. The dots-dark background consists of red $4 \times 4$-pixel dots at 30% density with a 457-ms lifetime and coherence fixed at 0%, so dots do not move directionally and are only redrawn by the lifetime mechanism. A unilateral red condition sets the full field of the corresponding eye to red while the other eye stays on dots-dark.

Hindbrain phase analysis used a 5,000-cycle bilateral-flash TAXIS. Each cycle contains 12 steps; the first 11 are bilateral dots-dark, and the first frame of the twelfth step is a bilateral full-field red flash with the remaining frames returning to dots-dark. Phototaxis direction decoding used a 200-cycle asymmetric TAXIS (taxis-asym), whose 30-step cycle runs 15 steps of left-red/right-dots-dark followed by 15 steps of left-dots-dark/right-red. The HBO intervention splits the two unilateral red conditions into independent 15-step trials, each reinitialized from a specified network state.

The additional combined-period TAXIS comprises five period blocks of 10, 20, 30, 40, and 60 steps concatenated in that order, each period repeated 100 times with equal first and second half-cycles. In the symmetric condition (taxis-sym-comb) the first half-cycle is bilateral full-field red and the second bilateral dots-dark; in the asymmetric condition (taxis-asym-comb) the first half-cycle is left-red/right-dots-dark and the second left-dots-dark/right-red. The dots-dark of both combined-period conditions is the 0%-coherence dots condition defined above, generated with the same method and parameters as taxis-asym; the dot state evolves continuously across period blocks and half-cycles and is not reset at condition switches.

Across this sweep the oscillator entrains over a limited middle band of stimulus periods (Supplementary Fig. 5g). The period ratio $T_{\mathrm{HBO}}/T_{\mathrm{stim}}$ stays near unity from 20 to 60 steps under the symmetric stimulus and from 20 to 40 steps under the asymmetric one, and departs from that band at the edges of the range: $1.417 \pm 0.302$ at 10 steps symmetric, and $1.796 \pm 0.405$ and $0.868 \pm 0.163$ at 10 and 60 steps asymmetric (mean ± s.d. across the nine models).

##### Definition of hindbrain oscillator-like units

Hindbrain oscillator-like units (HBOs) are defined in a separate 1,000-step bilateral dots-dark rollout. Candidates are first restricted to units whose anatomical *Region* label begins with $H$ and whose full-trajectory peak-to-peak activity reaches at least 0.1. Reference candidates are further restricted to

$$
\begin{aligned}
255 \leq X \leq 375, \\
570 \leq Y \leq 670,
\end{aligned}
\tag{S26}
$$

and split into left and right at $X = 320$. We computed all pairwise Pearson correlations among the standardized activity of the reference candidates and, starting from the most negatively correlated combination, greedily selected 20 negatively correlated, non-overlapping pairs spanning $X = 320$. Averaging the left and right members of these pairs separately gives the reference difference

$$h_{\text{ref}}(t) = \overline{a}_{\text{left ref}}(t) - \overline{a}_{\text{right ref}}(t). \tag{S27}$$

Every H-region unit $i$ passing the activity threshold was then scored by $r_i = \text{corr}\left[a_i(t), h_{\text{ref}}(t)\right]$, with positively correlated units entering the left-HBO candidate pool and negatively correlated units the right-HBO pool. Each of the nine models repeats this reference construction independently and keeps a balanced set by correlation strength within each sign pool, at most 1,000 per side. A model’s HBO set is then fixed before any later analysis (Fig. 5a; Supplementary Fig. 5a).

#### HBO phase-response analysis

Phase-response analysis uses each model’s dots-dark-defined original HBO. In that model’s bilateral-flash TAXIS rollout, with $a_L(t)$ and $a_R(t)$ the population mean activity of the original left and right HBO, we set $h(t) = a_L(t) - a_R(t)$, demeaned it, and took the instantaneous phase from its Hilbert transform,

$$\phi(t) = \arg\left\{\text{Hilbert}\left[h(t) - \overline{h}\right]\right\} \bmod 2\pi. \tag{S28}$$

The first two cycles of each rollout are discarded. The phase at each flash arrival is obtained by linearly extrapolating the unwrapped phase over the preceding 20 s, leaving a 1 s gap between the fitting window and the stimulus and requiring at least 8 valid points. Free-running samples exclude the flash step and the step on either side of it. Left and right HBO responses use the time derivative of the population activity, with the stimulus response taken as the derivative at the first step after the flash. Dividing phase into 120 equal-width bins, the response for $g \in \{L, R\}$ is

$$\Delta\dot{a}_g(\phi) = \mathbb{E}\left[\dot{a}_g \mid \text{flash}, \phi\right] - \mathbb{E}\left[\dot{a}_g \mid \text{free running}, \phi\right]. \tag{S29}$$

Each model completes phase estimation and response subtraction independently, after which the nine-model mean and between-model standard error are computed over the same phase bins (Fig. 5b).

#### SPN direction decoder and its evaluation

The phototaxis direction of Fig. 5c is estimated with a frozen SPN direction decoder that takes SPN activity from the real TURNING and ROTATION conditions as input. The decoder is a standardizer followed by binary $\ell_2$-penalized logistic regression at inverse regularization strength $C = 1$, trained with class-balanced weights; its standardization parameters and coefficients stay frozen across all TAXIS rollouts. With $\mathbf{a}_{m,t}^{\text{SPN}}$ the SPN activity of model $m$ at step $t$, the frozen decoder’s continuous direction score is

$$z_{m,t} = \boldsymbol{\beta}^{\mathsf{T}}\left(\frac{\mathbf{a}_{m,t}^{\text{SPN}} - \boldsymbol{\mu}}{\boldsymbol{\sigma}}\right) + \beta_0, \tag{S30}$$

where $z_{m,t} > 0$ reads as right and $z_{m,t} < 0$ as left. To correct each model’s direction zero point we estimated a bias from taxis-asym cycles 20–100. After discarding the first $q$ steps of each half-cycle, the mean scores of the left-red and right-red calibration samples, $\bar{z}_{m,L}^{(q)}$ and $\bar{z}_{m,R}^{(q)}$, define the midpoint

$$b_m^{(q)} = \frac{1}{2} \left( \bar{z}_{m,L}^{(q)} + \bar{z}_{m,R}^{(q)} \right). \tag{S31}$$

Cycles 101–200 form the held-out evaluation set, where a non-negative centered score $z_{m,t} - b_m^{(q)}$ decodes as right and a negative one as left. We re-estimated $b_m^{(q)}$ separately for $q = 0, 1, \ldots, 10$ and computed the within-model balanced direction accuracy

$$A_m(q) = \frac{1}{2} \left[ P_m(\widehat{d} = L \mid L, q) + P_m(\widehat{d} = R \mid R, q) \right]. \tag{S32}$$

##### Flow-guided sign-matched perturbation

Figure 5d uses the frozen phototaxis SPN Lasso (Eq. 4) to define both the behavioral objective and the post-intervention action labels. Flow discovery runs separately in each of the nine models. Each model uses its own original HBO set and draws 100 initializations without replacement from the dark trace interval $[7279, 7879)$, running 15-step bilateral dots-dark, left-red/right-dots-dark, and left-dots-dark/right-red trials from the same history; activity, membrane state, and facilitation state are averaged across initializations before the adjoint is computed on the condition-mean trajectory.

With bilateral dots-dark as baseline $b$ and unilateral condition $s \in \{L, R\}$, the recurrent firing-rate difference of source unit $i$ is

$$\Delta r_{m,i}^{(s)}(t) = \mathrm{ReLU}\left( \overline{v}_{m,i}^{(s)}(t) \right) - \mathrm{ReLU}\left( \overline{v}_{m,i}^{(b)}(t) \right), \tag{S33}$$

where the overbar denotes initialization-first state averaging, and the two direction objectives are

$$\begin{aligned} J_{m,L} &= \frac{1}{15} \sum_{t=1}^{15} (\hat{y}_{m,t0} - \hat{y}_{m,t1}), \\ J_{m,R} &= \frac{1}{15} \sum_{t=1}^{15} (\hat{y}_{m,t1} - \hat{y}_{m,t0}). \end{aligned} \tag{S34}$$

Embedding the frozen Lasso's direction gradient in the full recurrent neuron space and backpropagating along the model's own dynamics, with $w_{m,ij}$ the sign-preserving recurrent weight and $\lambda_{m,j}^{(s)}(t+1)$ the adjoint sensitivity to the next step's target recurrent drive, the edge-level signed effective flow over the 14 recurrent transitions of a 15-step trial is

$$F_{m,ij}^{(s)} = \frac{1}{14} \sum_{t=1}^{14} \Delta r_{m,i}^{(s)}(t) \, w_{m,ij} \, \lambda_{m,j}^{(s)}(t+1). \tag{S35}$$

For an original HBO source $i$ we summed over all of its recurrent outgoing edges, $G_{m,i}^{(s)} = \sum_j F_{m,ij}^{(s)}$. Left-flow and right-flow units are ranked independently within the model's pooled left-plus-right original HBO; each direction keeps the units with $G_{m,i}^{(s)} > 0$ and takes the shortest decreasing prefix whose cumulative positive flow first reaches 60% of that direction's total positive HBO flow.

For each selected unit we then took its mean natural activity change over the same 14-step source window,

$$D_{m,i}^{(s)} = \frac{1}{14} \sum_{t=1}^{14} \Delta r_{m,i}^{(s)}(t), \tag{S36}$$

and defined the exogenous drive as

$$u_{m,i}^{(s)} = \operatorname{sign}\left(D_{m,i}^{(s)}\right) \times 1.0, \tag{S37}$$

so a unit with $D_{m,i}^{(s)} > 0$ receives $+1$, one with $D_{m,i}^{(s)} < 0$ receives $-1$, and one with $D_{m,i}^{(s)} = 0$ receives no injection. The drive is additive on top of the normal recurrent input; it neither modifies connection weights nor clamps unit states.

Intervention testing draws a further 200 dark initializations per model, disjoint from that model’s flow-discovery initializations, with control and perturbation sharing the same history. The left-red/right-dots-dark trial drives the right-flow HBO and the left-dots-dark/right-red trial the left-flow HBO. Drive is applied only over steps 1–5, and steps 6–10 carry no drive and form the post-perturbation measurement window. Action decoding first computes a model-specific control bias $b_m = \mathbb{E}_{\text{control}}(\hat{y}_{m,t0} - \hat{y}_{m,t1})$ and then

$$\begin{aligned} d_{m,t} &= \hat{y}_{m,t0} - \hat{y}_{m,t1} - b_m, \\ M_{m,t} &= \max\left(|\hat{y}_{m,t0}|, |\hat{y}_{m,t1}|\right), \end{aligned} \tag{S38}$$

labeling a step left when $d_{m,t} > 0.0539$, right when $d_{m,t} < -0.0539$, and up otherwise, and rewriting it as stop when $M_{m,t} < 0.0093$. Left and right action proportions are computed within each model over its 200 initializations and steps 6–10, and the nine trained models are the paired statistical unit. Figure 5d runs four directional one-sided paired Wilcoxon signed-rank tests on the left and right action proportions under the two stimuli and applies Holm correction to them as a single family. With 9 of 9 fits consistent in sign, all four are saturated at the floor set by $n = 9$, so the figure reports the consistent-sign count rather than a $P$ value.

#### TAXIS direction effective flow

Figure 5e–l asks whether the effective flow carrying the TAXIS direction readout concentrates on a small number of hindbrain units, whether the original HBO carries more flow per unit, and how the HBO’s non-hindbrain upstream and within-hindbrain downstream units are distributed. The behavioral objective again uses the frozen phototaxis SPN Lasso, and the trials, the 100 dark initializations, the initialization-first state averaging, the firing-rate difference of Eq. S33, the direction objectives of Eq. S34, and the edge contribution $q_{m,ij}^{(s)}(t) = \Delta r_{m,i}^{(s)}(t)\, w_{m,ij}\, \lambda_{m,j}^{(s)}(t+1)$ follow the previous subsection. These panels use absolute flow only,

$$\begin{aligned} F_{m,ij,\text{abs}}^{(s)} &= \frac{1}{14} \sum_{t=1}^{14} \left| q_{m,ij}^{(s)}(t) \right|, \\ \overline{F}_{m,ij} &= \frac{1}{2} \left( F_{m,ij,\text{abs}}^{(L)} + F_{m,ij,\text{abs}}^{(R)} \right), \end{aligned} \tag{S39}$$

taking the absolute value within each stimulus direction and time step before averaging the two directions. All recurrent edges enter the analysis.

#### NH2H and H2H unit flow and cumulative analysis

Non-hindbrain-to-hindbrain (NH2H) takes units whose *Region* prefix lies in $\{\mathrm{H}, \mathrm{C}, \mathrm{S}\}$ as the target-side hindbrain scope and keeps edges whose source lies outside and target inside it; hindbrain-to-hindbrain (H2H) keeps only edges whose source and target regions both begin with $H$,

$$
\begin{aligned}
\mathcal{E}_m^{\mathrm{NH2H}} &= \{(i, j) : R_i \notin \{\mathrm{H}, \mathrm{C}, \mathrm{S}\},\ R_j \in \{\mathrm{H}, \mathrm{C}, \mathrm{S}\}\}, \\
\mathcal{E}_m^{\mathrm{H2H}} &= \{(i, j) : R_i \in \mathrm{H},\ R_j \in \mathrm{H}\}.
\end{aligned}
\tag{S40}
$$

The two scopes use different attribution rules. NH2H assigns each edge's full absolute flow to its target, whereas H2H uses the incident-flow convention and splits each edge's absolute flow equally between source and target,

$$
F_{m,j}^{\mathrm{NH2H}} = \sum_{i:(i,j)\in\mathcal{E}_m^{\mathrm{NH2H}}} \overline{F}_{m,ij}, \tag{S41}
$$

$$
F_{m,i}^{\mathrm{H2H}} = \frac{1}{2} \sum_{j:(i,j)\in\mathcal{E}_m^{\mathrm{H2H}}} \overline{F}_{m,ij} + \frac{1}{2} \sum_{j:(j,i)\in\mathcal{E}_m^{\mathrm{H2H}}} \overline{F}_{m,ji}. \tag{S42}
$$

Both rules leave the total edge flow unchanged. Writing $q \in \{\mathrm{NH2H}, \mathrm{H2H}\}$ for the analysis scope and $T_m^{(q)} = \sum_i F_{m,i}^{(q)}$ for the within-model total, each model ranks units by $F_{m,i}^{(q)}$ in decreasing order, with $\pi_m^{(q)}(k)$ the $k$-th unit. All units and the original HBO share this ranking and this denominator, giving the cumulative curves

$$
\begin{aligned}
C_{m,\mathrm{all}}^{(q)}(k) &= \frac{\sum_{r=1}^{k} F_{m,\pi_m^{(q)}(r)}^{(q)}}{T_m^{(q)}}, \\
C_{m,\mathrm{HBO}}^{(q)}(k) &= \frac{\sum_{r=1}^{k} F_{m,\pi_m^{(q)}(r)}^{(q)} \, \mathbb{I}\left[\pi_m^{(q)}(r) \in \mathcal{H}_m\right]}{T_m^{(q)}},
\end{aligned}
\tag{S43}
$$

so the endpoint of the HBO curve is the original HBO's share of that scope's total absolute flow. The unit count reaching cumulative fraction 0.9 is $K_m^{(q)} = \min\{k : C_{m,\mathrm{all}}^{(q)}(k) \geq 0.9\}$, and the nine models' curves are averaged pointwise on a common rank axis (Fig. 5e,i).

To compare the per-unit effective flow of the original HBO against non-HBO units we computed, for each model and scope,

$$
P_m^{(q)}(G) = \frac{1}{|G|} \frac{\sum_{i\in G} F_{m,i}^{(q)}}{T_m^{(q)}}, \tag{S44}
$$

with $G$ the original HBO or the non-HBO units of that scope. Each model contributes one HBO and one non-HBO value, and the nine models form the paired unit of a one-sided paired $t$-test asking whether the HBO's normalized effective flow per neuron is higher (Fig. 5f,j).

#### Anatomical mapping of HBO upstream and downstream units

NH2H-to-HBO upstream membership keeps the NH2H edges whose target belongs to model $m$'s original HBO and aggregates them by source,

$$
U_{m,i}^{\mathrm{NH2H}\to\mathrm{HBO}} = \sum_{j\in\mathcal{H}_m:\,(i,j)\in\mathcal{E}_m^{\mathrm{NH2H}}} \overline{F}_{m,ij}. \tag{S45}
$$

Sources with $U_{m,i} > 0$ are ranked by decreasing flow, and the shortest prefix whose cumulative contribution first reaches 90% of $\sum_i U_{m,i}$ forms that model's NH2H upstream membership.

HBO-to-H2H downstream membership first takes the set $\mathcal{T}_m^{0.9}$ of the model's leading $K_m^{(\mathrm{H2H})}$ units on the H2H all-unit cumulative curve, then keeps the H2H edges from original HBO sources into that set and aggregates them by target,

$$D_{m,j}^{\mathrm{HBO}\to\mathrm{H2H}} = \sum_{i\in\mathcal{H}_m:\,(i,j)\in\mathcal{E}_m^{\mathrm{H2H}}} \overline{F}_{m,ij}\,\mathbb{I}\left[j\in\mathcal{T}_m^{0.9}\right]. \tag{S46}$$

Targets with $D_{m,j} > 0$ and raw anatomical coordinate $Y_j > 500$ form that model's H2H downstream membership.

Writing $\mathcal{M}_m^{(\mathrm{NH2H})}$ and $\mathcal{M}_m^{(\mathrm{H2H})}$ for these two complete candidate sets and $W_{m,i}^{(q)}$ for the corresponding candidate flow, $U_{m,i}^{\mathrm{NH2H}\to\mathrm{HBO}}$ for $q = \mathrm{NH2H}$ and $D_{m,i}^{\mathrm{HBO}\to\mathrm{H2H}}$ for $q = \mathrm{H2H}$, the 12 regions used for regional analysis are determined separately in each scope. Unit flow is first normalized within each model's complete candidate set, $\widetilde{W}_{m,i}^{(q)} = W_{m,i}^{(q)} / \sum_{j\in\mathcal{M}_m^{(q)}} W_{m,j}^{(q)}$, and a region $R$ receives the within-model score

$$S_{m,R}^{(q)} = \sum_{i\in\mathcal{M}_m^{(q)}:\,R_i=R} \widetilde{W}_{m,i}^{(q)}, \tag{S47}$$

scored 0 when the region is absent from that model's candidate set. Averaging $S_{m,R}^{(q)}$ with equal weight over the nine models and taking the 12 highest-scoring regions in each scope fixes the regions used for anatomical labeling and regional lesions (Fig. 5g,k).

#### Regional lesions and behavioral impact

Regional lesions use each model's own complete candidate set, without the per-region display cap of Fig. 5g,k. For each scope we lesioned the 12 predetermined regions in turn, zeroing the output of every candidate unit in one region so that it no longer contributes to the recurrent update or the behavioral readout. Each model drew 3 of the 100 dark initializations used for effective flow, without replacement, and ran bilateral dots-dark, left-red/right-dots-dark, and left-dots-dark/right-red 15-step trials, with intact and lesioned runs sharing the same initial state.

For initialization $r$, the direction bias is estimated from the matched bilateral dots-dark rollout,

$$b_{m,r} = \frac{1}{15}\sum_{t=1}^{15}\left(\hat{y}_{m,r,t0}^{\mathrm{dark}} - \hat{y}_{m,r,t1}^{\mathrm{dark}}\right), \tag{S48}$$

and intact and lesioned continuous outputs share this $b_{m,r}$ before conversion to left, right, up, and stop by the fixed TAXIS turn and stop thresholds of Eq. S38. The behavioral impact of region $R$ in model $m$ is the fraction of mismatched action labels between the lesioned and matched intact runs over the two unilateral conditions, 3 initializations, and all 15 steps,

$$B_{m,R} = \frac{1}{3\times 2\times 15}\sum_{r=1}^{3}\sum_{s\in\{L,R\}}\sum_{t=1}^{15}\mathbb{I}\left[\ell_{m,R,r,s,t}^{\mathrm{lesion}} \neq \ell_{m,r,s,t}^{\mathrm{intact}}\right]. \tag{S49}$$

Each model and region yields one $B_{m,R}$, from which the nine-model mean and standard error follow, with regions ordered by decreasing cross-model mean impact (Fig. 5h,l).

### Supplementary Figures

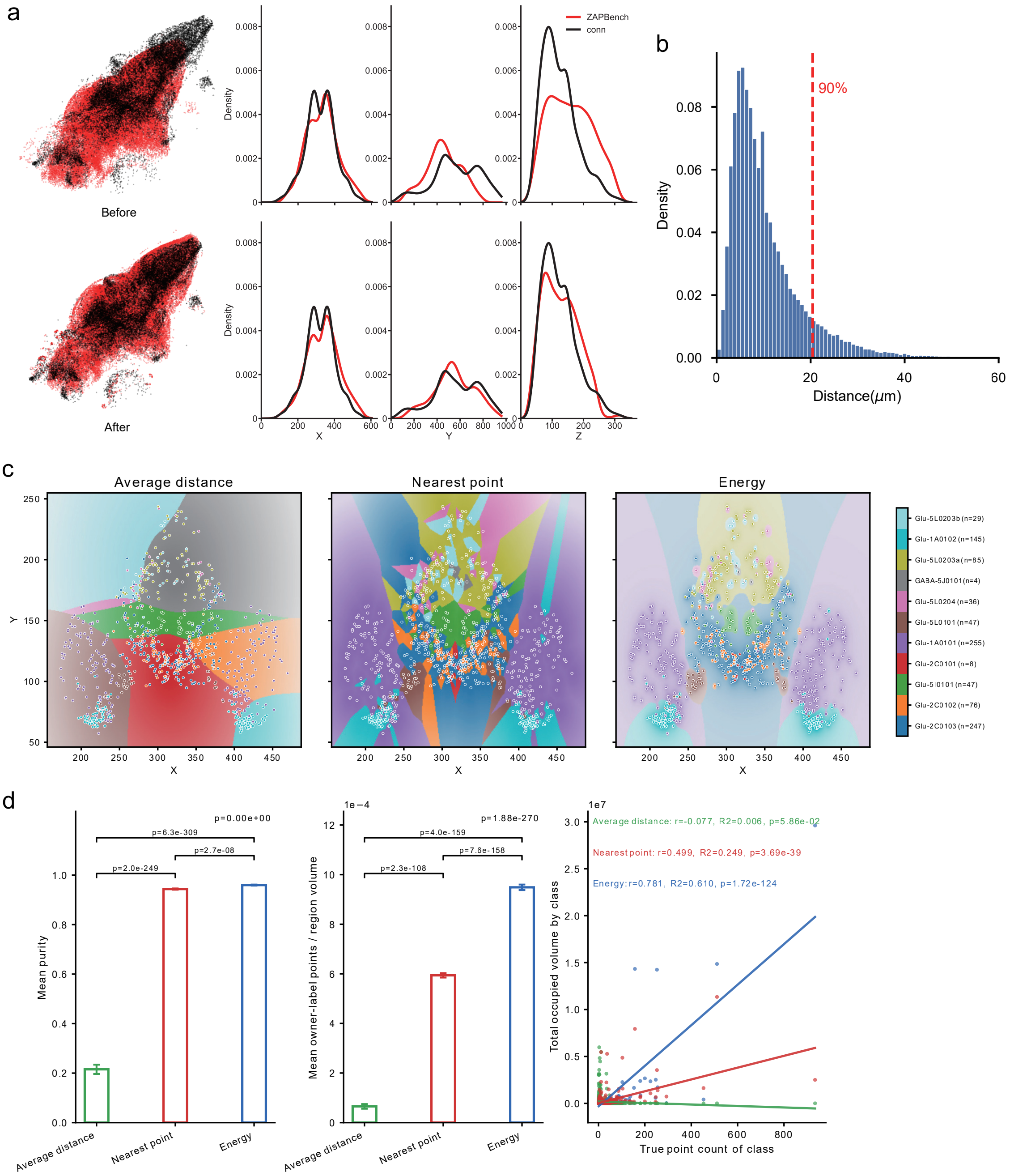


**Supplementary Fig. 1 | Registration of ZAPBench neurons to the reference atlas and validation of the energy-based spatial partition. a,** Registration quality. Top row, a generic registration method; bottom row, the registration used here. Left, a three-dimensional projection of the two registered point clouds; right, their marginal distributions along the $X$, $Y$, and $Z$ axes. We compared the first 71,721 neurons of the ZAPBench dataset against the atlas neuron set, keeping only atlas neurons with $Y \leq 958$ for consistency; all 71,721 ZAPBench neurons were retained. Red, ZAPBench; black, atlas. **b,** Nearest-neighbor distance from ZAPBench neurons to atlas neurons, as a normalized histogram of the three-dimensional Euclidean distance from each of the 71,721 ZAPBench neurons to the nearest point in the reference set. The abscissa is truncated at 60 $\mu$m; the red dashed line marks the 90th percentile, 20 $\mu$m.

**Supplementary Fig. 1 (continued) | c,** Three spatial-partition methods compared in the $XY$ plane around the central label `Glu-2C0103` ($n = 247$) and its ten nearest labels by three-dimensional centroid distance, given as label ($n$, centroid distance): `Glu-2C0102` (76, 7.08), `Glu-5I0101` (47, 18.94), `Glu-2C0101` (8, 23.35), `Glu-1A0101` (255, 27.44), `Glu-5L0101` (47, 46.35), `Glu-5L0204` (36, 57.68), `GABA-5J0101` (4, 61.28), `Glu-5L0203a` (85, 61.47), `Glu-1A0102` (145, 62.72), and `Glu-5L0203b` (29, 67.84). Dots are measured cell/ROI coordinates colored by label; background color is the label assigned to each grid point, on a $360 \times 360$ $XY$ grid whose bounds extend 6% beyond the $XY$ range of all plotted points. **Average distance** assigns each grid point to the label of smallest mean two-dimensional Euclidean distance; **Nearest point** to the label of smallest single-point distance; **Energy** to the label of greatest distance-decay energy $E = \sum_i \left(1/(1 + d_i^2/r^2)\right)^{\alpha}$, where $d_i$ is the distance from the grid point to the $i$-th point of the label (here $r = 1$, $\alpha = 1$). Background intensity encodes the winning label’s relative margin, robustly normalized between the 1st and 99th percentiles. **d,** Connected-component statistics for the three methods over all 600 labels and 13,815 points in three dimensions, not only the 11 labels of **c**; the analysis is restricted to the interior of the convex hull of the full point cloud. Each method assigns an owner label on a three-dimensional grid by the three-dimensional form of its rule in **c**, and adjacent voxels sharing an owner label are grouped into 3D connected components under 6-connectivity. **Mean purity** (left) is the fraction of points in each non-empty region that belong to its owner label ($5 \times 5 \times 5$ voxels): Average distance $0.2153 \pm 0.2897$ ($n = 240$), Nearest point $0.9436 \pm 0.1527$ ($n = 3733$), Energy $0.9597 \pm 0.1300$ ($n = 3833$) (mean $\pm$ s.d.); the Kruskal–Wallis $P$ underflows double precision, and all pairwise Mann–Whitney $U$ tests give $P < 2.7 \times 10^{-8}$. **Mean owner-label points per region volume** (middle) is the owner-label point count of each non-empty region divided by its volume ($10 \times 10 \times 10$ voxels): Average distance $(6.54 \pm 14.53) \times 10^{-5}$ ($n = 239$), Nearest point $(5.94 \pm 4.99) \times 10^{-4}$ ($n = 3077$), Energy $(9.49 \pm 4.55) \times 10^{-4}$ ($n = 1709$); Kruskal–Wallis $P = 1.88 \times 10^{-270}$, all pairwise Mann–Whitney $U$ $P < 2.3 \times 10^{-108}$. **Right,** each true label’s point count against the total volume it is assigned, with a linear regression. Energy gives the closest agreement (slope $21616.90$, Pearson $r = 0.781$, $P = 1.72 \times 10^{-124}$), ahead of Nearest point (slope $6293.14$, $r = 0.499$, $P = 3.69 \times 10^{-39}$) and Average distance (slope $-789.62$, $r = -0.077$, $P = 0.0586$). Across region purity, owner-label point density per unit volume, and the agreement between point count and assigned volume, the Energy partition outperforms the other two.

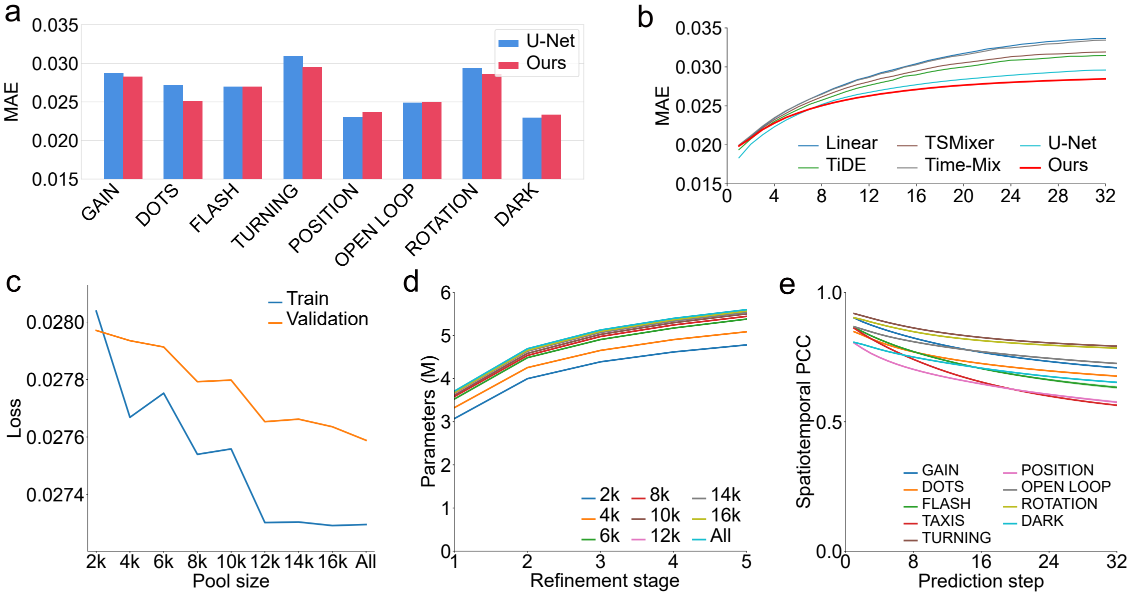



**Supplementary Fig. 2 | Prediction error resolved by condition and horizon, and the effect of reference-pool size on connectivity refinement.** **a,** Per-condition MAE of the model and the U-Net over the full 32-step horizon for the eight training conditions. Each condition’s error is pooled over that horizon and the 70,515 non-RGC neurons; blue, U-Net; red, ours. Lower is more accurate. Ours is lower in five conditions; the U-Net is slightly lower on POSITION, OPEN LOOP, and DARK. **b,** The 32-step error vectors of Fig. 2e as curves of MAE against horizon (linear, TiDE, TSMixer, Time-Mix, U-Net, ours). Abscissa, future step; ordinate, grand-average MAE over the eight training conditions and the 70,515 non-RGC neurons. **c,** Training and validation loss for reference-neuron-pool sizes $N = 2{,}000$, 4,000, 6,000, 8,000, 10,000, 12,000, 14,000, 16,000, and the full pool ($N = 18{,}193$); blue, training; orange, validation. Each point averages the 5 refinement stages and 5 epochs per stage of that pool size (25 values per loss). **d,** Recurrent-connection parameter count after each of the 5 successive refinement stages, colored by the nine pool sizes of **c**. Each point is a single parameter count, not averaged over epochs. **e,** Spatiotemporal Pearson correlation coefficient (PCC) between predicted and recorded whole-brain activity as a function of prediction step for each visual condition.

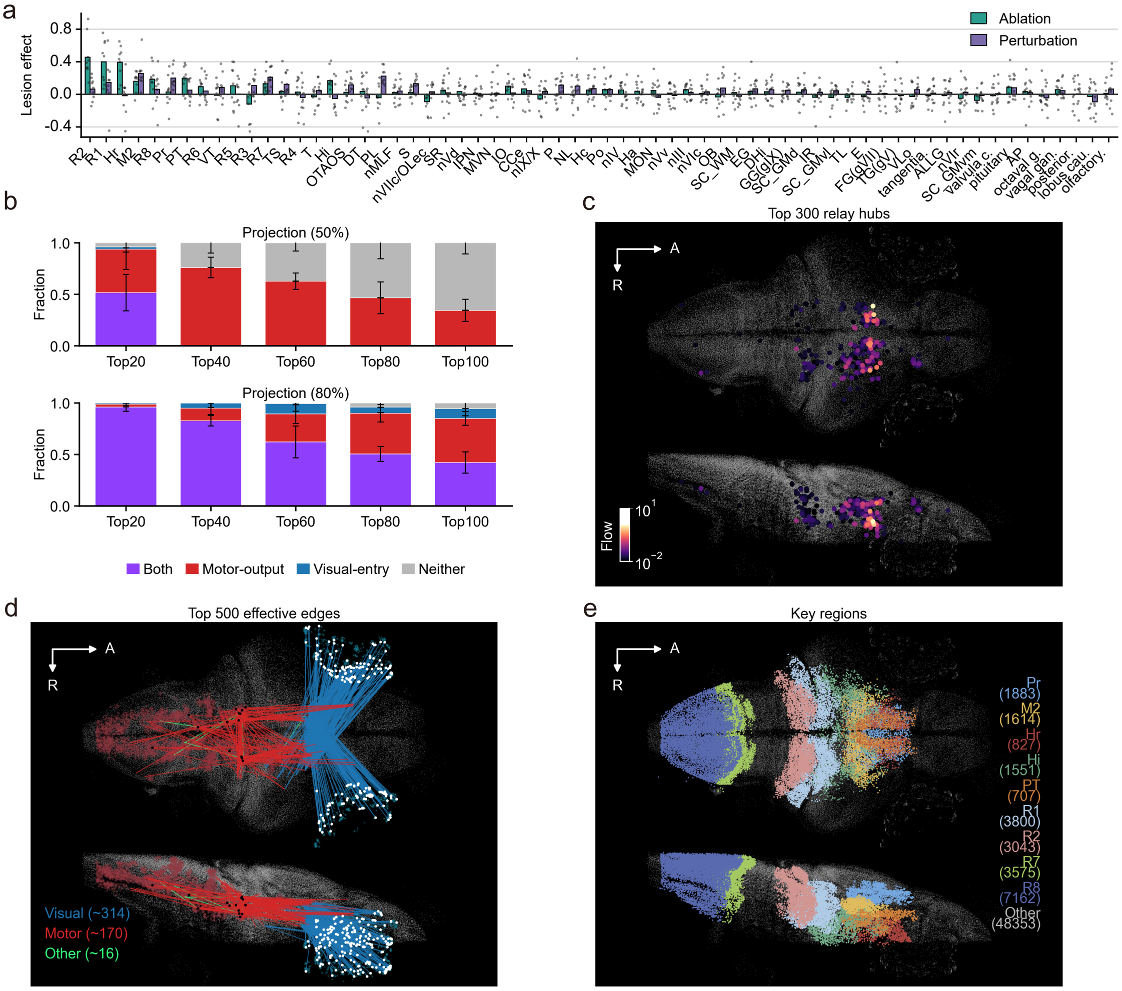


**Supplementary Fig. 3 | Region-wise lesion effects and effective-flow analysis of gain adaptation. a,** Whole-brain counterpart of Fig. 3d. Ablation and perturbation lesion effects for every annotated region except RGCs, across the nine model fits. Error bars, variation across those fits, which differ in both connection initialization and parameter initialization. Regions ordered by decreasing effective inflow; regions of greater effective inflow generally show stronger lesion effects. Regional importance is quantified by effective inflow rather than outflow because effective flow is not recorded beyond the SPN output layer, so outflow underestimates regions adjacent to the readout. **b,** Overlap between the relay hubs of Fig. 3e, defined by effective inflow alone, and the visual-entry targets and motor-output sources that carry 80% of their respective flows. Nearly all of the top 20 relay hubs fall within both reference sets, placing them downstream of visual entry and upstream of motor output. **c,** Spatial distribution of the top 300 relay hubs, colored by effective inflow. The highest-inflow neurons are few and concentrate in the forebrain, with a smaller population in the anterior hindbrain. **d,** Spatial distribution of the top 500 effective-flow edges. The analysis does not predefine visual-entry or motor-output projections, yet the highest-flow edges lie predominantly along both pathways; Fig. 3f,g resolves those two projections on this basis. **e,** Spatial distribution of neurons in the key regions of Fig. 3d,i,j.

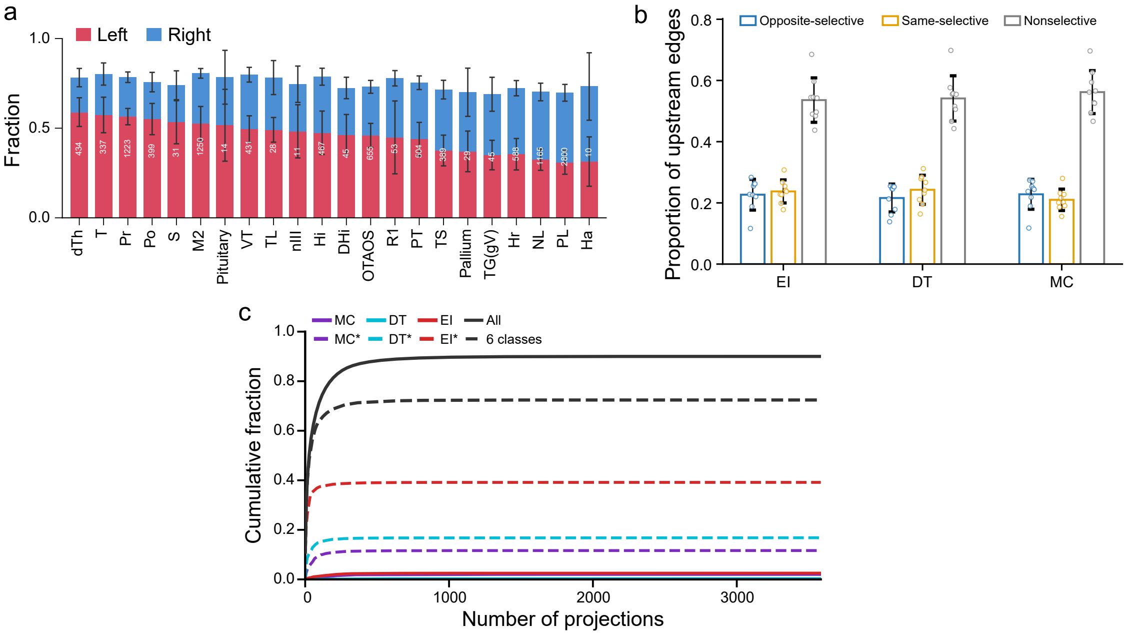


**Supplementary Fig. 4 | Regional distribution of DOTS direction selectivity, upstream connection composition, and cumulative effective flow over population projections. a,** Regional direction selectivity of the non-retinal RGC direct downstream units across the nine models. Activity is processed as in Fig. 4e; for each model and unit we took the leftward-minus-rightward activity difference at 100% coherence, $\text{score} = \bar{z}_{\text{left}} - \bar{z}_{\text{right}}$, and called units with $\text{score} > 1$ left-selective and $\text{score} < -1$ right-selective. Red and blue stacked bars, the equally weighted nine-model mean fraction of left- and right-selective units in each region; the error bar at the red–blue junction gives the s.d. of the left-selective fraction across models and the error bar at the bar top that of the two fractions summed. Numbers within bars, the per-model mean unit count of that region; only regions averaging at least 10 units per model are shown. Regions are first split into left- and right-dominant by whichever selectivity fraction is larger; left-dominant regions are ordered by decreasing left-selective fraction and right-dominant regions by increasing right-selective fraction, placing the most strongly right-selective region at the far right. **b,** Selectivity composition of the direct upstream edges received by the strictly selected rhombomere 1–3 EI (evidence integrator), DT (dynamic threshold), and MC (motor command) targets of Fig. 4h. Direct upstream sources are restricted to the RGC direct non-retinal downstream units of the midbrain, posterior tuberculum, and thalamus, and are classified relative to each target’s preferred direction as opposite-selective, same-selective, or nonselective. For every target carrying at least one classified upstream edge, the three edge counts are divided by their sum; the resulting fractions are averaged within a model by functional class and then pooled across the nine models. Blue, orange, and gray open bars, the model mean for opposite-selective, same-selective, and nonselective edges; open circles, individual models; error bars, s.d. across models. **c,** Directed population-level cumulative distribution of the same whole-brain absolute effective flow as Fig. 4k–m. Each model uses its own set of units first reaching cumulative flow 0.9; a recurrent edge contributes its full flow when both endpoints lie in that set, half when one does, and none otherwise. Included edges are aggregated from source to target population and ranked by absolute effective flow within each model, giving 2,577–3,584 nonzero directed projections per model. Abscissa, cumulative number of projections; ordinate, cumulative fraction of that model’s whole-brain absolute effective flow. Curves are pointwise nine-model means on a common rank axis, with shorter sequences held at their final value beyond their endpoint. Black solid, all projections, ending near 0.9; red, cyan, and purple, projections involving EI, DT, and MC, solid for the strict groups satisfying both the rhombomere 1–3 and the hemisphere-consistency restriction and dashed for the corresponding asterisked complements; black dashed, the six functional groups combined, ending at $0.724 \pm 0.088$ (mean ± s.d.). A projection involving several groups has its flow split equally among them, avoiding double-counting in the combined curve.

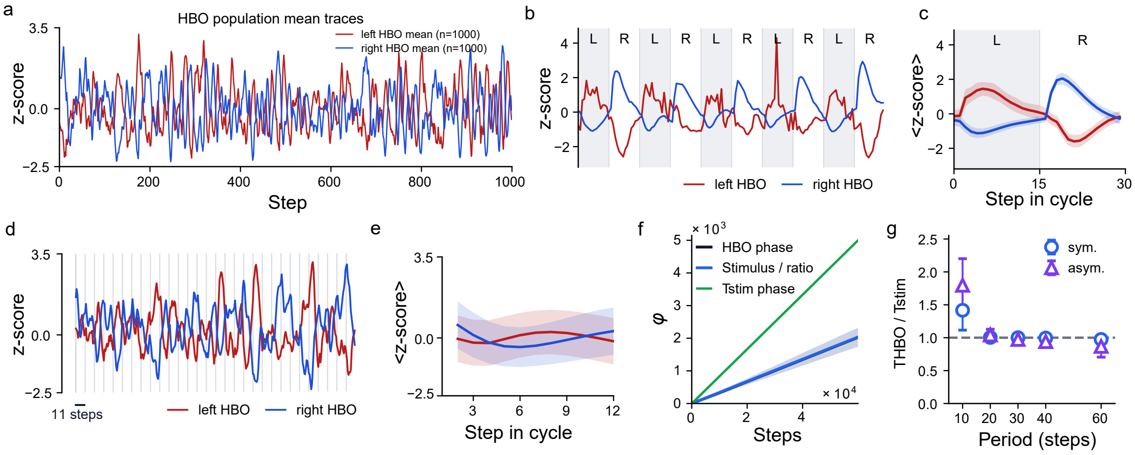


**Supplementary Fig. 5 | Population dynamics and periodic responses of the dots-dark-defined hindbrain oscillator-like (HBO) units under asymmetric and periodic TAXIS stimuli.** Panels **a–e** use one representative model and **f**,**g** pool the nine independently trained models. Each model's original HBO is defined in a separate 1,000-step bilateral dots-dark rollout and held fixed through the later analyses. Left HBO, red; right HBO, blue; shaded bands, s.d. **a,** Population mean activity of the original left and right HBO in the bilateral dots-dark rollout. The representative model carries 1,000 units per side; each side is averaged over its units and then $z$-scored along the full 1,000-step trajectory. **b,** Population activity of the direction-selective HBO subsets under the asymmetric TAXIS (taxis-asym) stimulus. Starting from the model's 1,000 original HBO units per side, each unit was $z$-scored along the full 6,000-step taxis-asym rollout; a left-HBO unit had to exceed a mean standardized activity of $0.25$ in the first 15-step half-cycle and fall below $-0.25$ in the second, with the mirror-image criterion for right-HBO units, and the top 20 units per side by the first-minus-second difference were kept. Curves show their population mean, $z$-scored over the full rollout, across cycles 10–14. In each 30-step cycle the first 15 steps are left-red/right-dots-dark (gray background, L) and the last 15 are left-dots-dark/right-red (white background, R). **c,** The activity of **b** folded on the 30-step cycle over the full 200-cycle taxis-asym rollout; line and shading, mean ± s.d. over 200 cycles, with half-cycle shading and L/R labels as in **b**. The red left HBO in the L half-cycle and the blue right HBO in the R half-cycle show opposite lateralized modulation. **d,** Population mean activity of the original left and right HBO over cycles 601–630 of a 5,000-cycle bilateral-flash TAXIS rollout. Each 12-step cycle carries 11 steps of bilateral dots-dark; the first frame of the twelfth step is a bilateral full-field red flash and its remaining 10 frames return to dots-dark. Each side's population mean is $z$-scored with the mean and s.d. of the full 60,000-step rollout; gray vertical lines, cycle boundaries; horizontal scale bar, 11 steps. **e,** The same rollout averaged after aligning on the 12-step stimulus cycle. The first two cycles are discarded and cycles 3–5000 are folded; line and shading, mean ± s.d. over 4,998 cycles, under the same full-rollout standardization as **d**. **f,** Cumulative phase of the HBO oscillation against the periodic visual stimulus under bilateral-flash TAXIS. For each model the original left-minus-right HBO population mean gives a difference signal that is demeaned, Hilbert-transformed, unwrapped, and divided by $2\pi$ to read as accumulated cycles; the first two cycles are excluded from period estimation. Black, accumulated HBO phase; green, the accumulated stimulus phase set by the bilateral flash timing; blue, the period-matched reference obtained by scaling the stimulus phase by each model's measured $T_{\mathrm{HBO}}/T_{\mathrm{stim}}$. Line and shading, mean ± s.d. across the nine models. Across models $T_{\mathrm{HBO}} = 29.93 \pm 3.77$ steps against $T_{\mathrm{stim}} = 12$ steps, so $T_{\mathrm{HBO}}/T_{\mathrm{stim}} = 2.494 \pm 0.314$ (mean ± s.d.). **g,** Change of the HBO period with stimulus period under symmetric and asymmetric combined-period TAXIS. Each condition runs period lengths of 10, 20, 30, 40, and 60 steps in that order, each repeated 100 times. In the symmetric condition the first half-cycle is bilateral red and the second bilateral dots-dark; in the asymmetric condition the first half-cycle is left-red/right-dots-dark and the second left-dots-dark/right-red. For each model and period block, $T_{\mathrm{HBO}}$ is estimated as in **f** from the phase slope of the left-minus-right difference signal, and the ratio $T_{\mathrm{HBO}}/T_{\mathrm{stim}}$ is formed. Circles and triangles, symmetric and asymmetric conditions; horizontal dashed line, $T_{\mathrm{HBO}}/T_{\mathrm{stim}} = 1$.
